# Tahoe Signatures: a validated gene-set resource for interpreting perturbation transcriptomics

**DOI:** 10.64898/2026.12.03.771174

**Authors:** Aiden M. Sababi, Nicole Thomas, Ali Chegini, Jesse Zhang, Shreshth Gandhi, Hani Goodarzi, Nima Alidoust, Johnny Yu, Daniele Merico

**Affiliations:** Tahoe Therapeutics, South San Francisco, CA, USA; Arc Institute, Palo Alto, CA, USA; Department of Biochemistry and Biophysics, University of California, San Francisco, San Francisco, CA, USA

**Author notes:** Equal contribution (Aiden M. Sababi, Nicole Thomas, Ali Chegini).

## Abstract

We present Tahoe Signatures, a compact panel of 37 gene-sets for interpreting cell-autonomous cancer processes. In cancer cell lines, 34 of the 37 tested processes had a validated readout.

Gene-sets capturing various aspects of gene function and perturbation response are commonly used for genomics data analysis by biologists and, increasingly, AI agents. MSigDB is a popular and authoritative source. It includes a highly curated set of 50 hallmarks and 189 oncogenic signature gene-sets.

While analyzing large-scale perturbation atlases, including non-public proprietary data, we discovered that MSigDB hallmark and oncogenic signatures do not always behave in the expected way.

We are publishing Tahoe Signatures as a validated selection of MSigDB and other published gene-sets. We demonstrate that these gene-sets are better than randomly sampled ones, and capture more information than mere proliferation modulation. They constitute a compact and biologically grounded set of features to interpret transcriptomic drug response or other perturbation experiments relevant to oncology.

The selected gene-sets and their validation evidence are listed in the supplementary tables.

## Introduction

Gene-sets capturing gene functions, pathways, regulatory modules and perturbation response signatures are commonly used for genomics data analysis, often for gene-set enrichment after differential expression analysis (Khatri et al., 2012; Reimand et al., 2019).

MSigDB is a popular and authoritative resource developed by the Broad Institute. It includes gene-sets derived from Gene Ontology annotations, various pathway databases as well as a highly curated set of 50 hallmarks and 189 oncogenic signature gene-sets (Liberzon et al., 2015; Subramanian et al., 2005).

Profiling transcriptomic drug response in cell lines (or other models) is a valuable approach to characterize drug mechanisms, potential off-targets and adaptive programs. This approach was spearheaded by the Broad LINCS dataset (Lamb et al., 2006; Subramanian et al., 2017), and later executed at scale and single cell resolution using the sci-Plex platform (Srivatsan et al., 2020). We released an even larger-scale single-cell resolution transcriptomics atlas, profiling 24-hour drug response in 50 diverse cancer cell lines treated with 1,100 drug-dose conditions, called “Tahoe-100M” (Zhang et al., 2026).

Systematic differential expression analysis of Tahoe-100M drug response, in particular looking at drugs with well-characterized mechanisms of action (MOA) and cognate signature gene-sets, revealed that MSigDB hallmarks and C6 oncogenic signatures do not always respond in the expected way. For example, HALLMARK_PI3K_AKT_MTOR_SIGNALING is not consistently downregulated by PI3K/AKT inhibitors as expected. While this may be occasionally attributed to material experimental errors, insufficient response at 24 hours, or other unexpected cell line and drug behaviour, we decided to undertake a systematic gene-set validation analysis. We focused on cell-autonomous oncology processes, since they can be more reliably profiled in cell lines in vitro, without requiring the in-vivo tumour microenvironment. We identified 42 processes, of which 37 were deemed testable, and derived 252 gene-sets for these 37 processes from MSigDB or other published resources (including PROGENy (Schubert et al., 2018) and more bespoke studies). Our evaluation framework is based on two methodological arms and three atlas-scale datasets. The first methodological arm consists of testing the association between the aggregate gene-set expression level at baseline and cognate genetic driver events (or occasionally other cell line features, such as genomic mutation signatures) in extensively characterized CCLE cell lines (Barretina et al., 2012; Ghandi et al., 2019), based on the DepMap project data release (Arafeh et al., 2025). For example, KRAS gain of function cell lines are expected to exhibit increased baseline expression of the KRAS signalling signature, compared to wild-type cell lines. The second methodological arm consists of testing the association between the gene-set level differential expression observed in response to drugs and the drug mechanism of action, whenever matching the two is possible. If applicable, only cell lines expected to respond are considered. For example, in cell lines with intact TP53, treatment by DNA-targeting chemotherapeutics should result in increased p53 pathway signature expression, compared to other drugs. For transcriptomic drug response, we used the Tahoe-100M dataset and a similar proprietary one profiling many additional drugs. For both arms, gene-set expression scores were based on RNA-seq bulk or scRNA-seq pseudobulk data and Vision (DeTomaso et al., 2019), following our published work for the Tahoe-100M dataset (Zhang et al., 2026).

For the DepMap arm, we additionally verified that associations are robust to cancer lineage correction, which is particularly important since baseline expression may be primarily driven by lineage and only spuriously correlate with genetic drivers. For the drug response arm, differential expression was quantified by comparing each cell line’s expression profile after drug treatment to vehicle (DMSO) matched by experimental plate (again, following our published work for the Tahoe-100M dataset), thus a correction by lineage is not required.

Prior work suggested that transcriptomic drug response is largely driven by proliferation-related effects (Szalai et al., 2019). Therefore, for both arms, we also assessed whether associations persist after correcting for the S and G2/M phase scores inferred based on gene expression, thus modelling the drug proliferation effect. Inferred cell-cycle phase was a prominent factor explaining single-cell expression variation in Tahoe-100M (Zhang et al., 2026).

Since some gene-sets may be defined using a similar strategy to our evaluation framework, we adopted a rigorous approach to identify circularity issues, and selected optimal gene-sets while minimizing circularity. Notably, most of the gene-sets assessed are either derived from a multiplicity of experimental sources or rely primarily on genetic perturbation experiments, and thus receive a low circularity score.

Our gene-set evaluation results showed that, in several cases, MSigDB hallmarks or C6 gene-sets don’t perform well, and should be replaced by a different gene-set. While limited to 13 processes, PROGENy (Schubert et al., 2018) gene-sets performed particularly well.

We finally selected optimal and validated gene-sets for 34 out of 37 processes. We demonstrate that these gene-sets are better than randomly sampled ones, although different processes can present a higher or lower bar for randomly-sampled gene-sets. For example, HDAC inhibitors induce very large transcriptomics changes that can be captured, to a certain extent, even by randomly-sampled gene-sets. These gene-sets constitute a compact and biologically grounded set of features to interpret transcriptomic drug response or other perturbation experiments, with a focus on cell-autonomous oncology but also with broader utility.

Considering that genomics data analysis is increasingly performed by automated AI agentic systems (Corpas et al., 2026; Liu et al., 2026), we believe this work is foundational to ensure the right signature gene-sets are used. In our experience, while agentic systems have achieved a high level of sophistication, they still benefit from systematic validation and benchmarking analysis (such as the one presented here), identifying optimal resources and pipelines. In its absence, they may select gene-sets only based on their description, or assess their validity in an inconsistent way.

We plan to make the panel available through Tara, Tahoe’s autonomous research agent plugin. Tara enables researchers to seamlessly query and analyze Tahoe-100M and other publicly-available data using natural language prompts. Its tool kit is designed to support accurate and efficient retrieval as well as analysis of single cell expression data.

## Results

### Gene-set panel construction

We identified 42 processes relevant to cell-autonomous oncology, with available signature gene-sets. These include cell cycle phase and proliferation; growth factor signalling pathway activity signatures, such as EGFR/ ERBB, RAS/RAF/MEK/ERK, PI3K/AKT; activity signatures for developmental signalling pathways important in cancer, such as WNT and Hippo; cytokine response pathways, such as interferon and JAK/STAT; nuclear receptor modulation and chromatin regulation, including estrogens, glucocorticoid and HDAC inhibition response; DNA damage response; other stress or detoxification responses, such as hypoxia and unfolded protein response; metabolic processes, such as cholesterol synthesis; and finally, lysosome and autophagy related processes. Of these 42 processes, 37 were deemed testable in DepMap or the drug response atlases (see Table 1). For the remaining 5 processes (glycolysis, OXPHOS, fatty-acid metabolism, xenobiotic metabolism and Hedgehog signalling), we found no driver alteration or drug class in our datasets that would give a specific test with a clear expected direction. For Hedgehog, a test with SMO inhibitors was set up but then retired, because Hedgehog signalling is rarely cell-autonomous in culture.

**Table 1.** Tests for the 37 tested cancer processes. Each process lists the tests that count toward validation; the tests that do not count (supportive / display only) are listed in Supplementary Table S2. DepMap arm: cell lines with the alteration versus wild-type lines for the same gene or module (tumour suppressors: strict bi-allelic loss), or expression-defined, HRD, ALT and genome-state groups versus the other lines; continuous scores are tested by Spearman correlation (only for MSI score: Pearson); n, lines with the alteration (both group sizes in Supplementary Table S2). Drug response arm: number of compounds per mechanism-of-action class in Tahoe-100M (T100M) and in the proprietary atlas (Prop.); line subset (n), number of cell lines, given as T100M / Prop. when the two atlases differ. Five processes have no test and are not shown; the gene-sets of the four metabolic processes are accepted on source authority, while Hedgehog awaits validation data. Abbreviations: ALT, alternative lengthening of telomeres; AUC, area under the receiver operating characteristic curve; CHORD, classifier of homologous recombination deficiency; CIN, chromosomal instability; DSB, double-strand break; ER/AR, estrogen/androgen receptor; HR, homologous recombination; HRD, HR deficiency; MSI, microsatellite instability; SERM/SERD, selective ER modulator/degrader; TKI, tyrosine kinase inhibitor.

|  | **DepMap arm** | **Drug response arm** Tahoe-100M and Proprietary atlas |  |  |  |  |
| **Process** | **Feature, n altered lines, expected direction** | **Drug class** | **T100M** | **Prop.** | **Line subset (n)** | **Exp.** |
|---|---|---|---|---|---|---|
| **CELL CYCLE AND CELL FATE** |  |  |  |  |  |  |
| **Proliferation/cell cycle** | RB1 loss 129 ↑ | CDK4/6 inhibitor | 3 | 5 | RB1-intact (40 / 39) | ↓ |
| **p53** | TP53 loss 852 ↓ p53 pathway 1183 ↓ | DNA-targeted chemotherapy | 19 | 31 | TP53 wild-type (15) | ↑ |
| **Apoptosis** | TP53 loss 852 ↓ | DNA-targeted chemotherapy | 19 | 31 | TP53 wild-type (15) | ↑ |
|  |  | Proteasome inhibitor | 3 | 3 | All lines | ↑ |
| **Senescence** | – | CDK4/6 inhibitor | 3 | 5 | RB1-intact (40 / 39) | ↑ |
|  |  | DNA-targeted chemotherapy | 19 | 31 | TP53 wild-type (15) | ↑ |
| **GROWTH-FACTOR AND ONCOGENIC SIGNALLING** |  |  |  |  |  |  |
| **KRAS** | KRAS driver 250 ↑ | KRAS/RAS-pathway inhibitor | 3 | 2 | KRAS G12C (6) | ↓ |
| **RAS/RAF/MEK/ERK** | RAS–RAF–MEK–ERK pathway 593 ↑ BRAF driver 151 ↑ NRAS driver 85 ↑ KRAS driver 250 ↑ | pan-RAF, MEK or ERK inhibitor | 6 | 6 | All lines | ↓ |
|  |  | BRAF V600E inhibitor | 3 | 3 | BRAF V600E (7) | ↓ |
| **EGFR** | EGFR driver 51 ↑ EGFR TKI-sensitive mutation 14 ↑ | EGFR-selective inhibitor | 5 | 4 | All lines | ↓ |
|  |  | pan-ERBB inhibitor | 3 | 4 |  |  |
| **ERBB2** | ERBB2 driver 58 ↑ | HER2-selective inhibitor | 1 | 1 | ERBB2-altered (3) | ↓ |
|  |  | pan-ERBB inhibitor | 3 | 4 |  |  |
| **PI3K/AKT** | PI3K–AKT pathway 339 ↑ PIK3CA driver 156 ↑ PTEN loss 149 ↑ | pan-PI3K, PI3K–mTOR or AKT inhibitor | 5 | 0 | All lines | ↓ |
|  |  | AKT inhibitor | 3 | 0 |  |  |
|  |  | PI3Kα inhibitor | 1 | 1 | PIK3CA-altered (11) | ↓ |
| **mTORC1** | mTOR pathway 116 ↑ STK11 loss 70 ↑ | mTOR inhibitor | 6 | 3 | All lines | ↓ |
| **MYC** | MYC driver 118 ↑ MYCN driver 40 ↑ MYC pathway 197 ↑ | MYC degrader | 0 | 1 | All lines | ↓ |
| **DEVELOPMENTAL SIGNALLING AND CELL STATE** |  |  |  |  |  |  |
| **WNT/β-catenin** | APC loss 52 ↑ CTNNB1 driver 45 ↑ WNT pathway 123 ↑ | – |  |  |  |  |
| **YAP/Hippo** | NF2 loss 39 ↑ Hippo pathway 79 ↑ YAP1 driver 31 ↑ | – |  |  |  |  |
| **TGF-β** | SMAD4 loss 110 ↓ TGFBR2 loss 38 ↓ TGF-β pathway 155 ↓ | – |  |  |  |  |
| **Notch** | NOTCH1 driver 13 ↑ NOTCH1 loss 13 ↓ | – |  |  |  |  |
| **EMT** | Breast basal B subtype 11 vs other breast lines ↑ | – |  |  |  |  |
| **CYTOKINE-RESPONSIVE SIGNALLING** |  |  |  |  |  |  |
| **JAK/STAT** | JAK1 loss 15 ↓ | JAK/STAT inhibitor | 3 | 10 | All lines | ↓ |
| **Interferon** | JAK1 loss 15 ↓ | JAK/STAT inhibitor | 3 | 10 | All lines | ↓ |
| **NF-κB/TNF** | – | Glucocorticoid receptor agonist | 6 | 49 | NR3C1-expressing (26 / 25) | ↓ |
|  |  | Proteasome inhibitor | 3 | 3 | All lines | ↓ |
| **NUCLEAR RECEPTORS** |  |  |  |  |  |  |
| **Glucocorticoid response** | – | Glucocorticoid receptor agonist | 6 | 49 | NR3C1-expressing (26 / 25) | ↑ |
| **Estrogen** | ER-high, by ESR1 expression 22 ↑ | Estrogen receptor agonist | 2 | 10 | ER-high line (1) | ↑ |
|  |  | SERM/SERD | 1 | 4 | ER-high line (1) | ↓ |
| **Androgen** | AR-high, by expression 22 ↑ | – No AR-high panel lines. |  |  |  |  |
| **Retinoic acid** | – | Retinoid receptor agonist | 4 | 2 | All lines | ↑ |
| **GENOME INTEGRITY** |  |  |  |  |  |  |
| **Double-strand-break repair/HR (BRCAness)** | DSB repair (HR) pathway 23 ↑ Genomic-scar HRD 70 ↑ CHORD HR-deficient 20 ↑ HRDsum score (continuous) ↑ | – |  |  |  |  |
| **DNA repair (general/MMR)** | Mismatch repair pathway 49 ↑ MSI score (continuous) ↑ | – |  |  |  |  |
| **Chromosomal instability** | CIN score (continuous) ↑ Aneuploidy score (continuous) ↑ Whole-genome doubling 893 ↑ | – |  |  |  |  |
| **Telomere maintenance (TERT vs ALT)** | TERT driver 339 ↑ ALT lines 15 ↓ | – |  |  |  |  |
| **CHROMATIN REGULATION** |  |  |  |  |  |  |
| **HDAC response** | – | HDAC inhibitor | 3 | 5 | All lines | ↑ |
| **Polycomb/PRC2** | EZH2 driver 15 ↓ SMARCB1 loss 28 ↓ | – |  |  |  |  |
| **SWI/SNF loss (SMARCA4)** | SMARCA4 loss 53 ↓ | – |  |  |  |  |
| **STRESS RESPONSES** |  |  |  |  |  |  |
| **Hypoxia** | VHL loss 23 ↑ | – |  |  |  |  |
| **NRF2** | KEAP1 loss 30 ↑ NFE2L2 driver 26 ↑ NRF2 pathway 57 ↑ | – |  |  |  |  |
| **Oxidative stress/ROS** | KEAP1 loss 30 ↑ NFE2L2 driver 26 ↑ NRF2 pathway 57 ↑ | – |  |  |  |  |
| **Unfolded protein response** | – | Proteasome inhibitor | 3 | 3 | All lines | ↑ |
| **Integrated stress response (ATF4)** | – | Proteasome inhibitor | 3 | 3 | All lines | ↑ |
| **METABOLISM** |  |  |  |  |  |  |
| **Cholesterol synthesis** | – | HMGCR inhibitor | 2 | 9 | All lines | ↑ |
| **LYSOSOME AND AUTOPHAGY** |  |  |  |  |  |  |
| **Lysosome biogenesis/TFEB program** | – | Lysosomotropic drug | 0 | 4 | All lines | ↑ |

↑ higher or ↓ lower expected gene-set score, in altered lines (or with a higher continuous score) and after treatment versus control. – no test in that arm.

Candidate gene-sets were collected with the help of AI agents, under rules fixed before the validation stage, and only limited revisions afterwards; the human authors reviewed every inclusion decision (see ‘Agentic gene-set generation from published resources’) and the final selection (see ‘Validation rule and final selection’).

In conclusion, we assembled 252 testable gene-sets in total (29 Hallmark, 56 C6, 26 pathways and GO, 33 CGP, 22 PROGENy and 86 literature gene-sets, counting each half of a signed _UP / _DN pair and each PROGENy version as a gene-set). For the four metabolic processes, we kept the corresponding Hallmark gene-sets on the authority of the source, without validation; the Hedgehog gene-set is not invalidated, but would require validation data from a setting where the pathway is active before it can be admitted. Since some gene-sets were relevant for more than one process, we evaluated 268 gene-set and process pairs.

### Evaluation framework

Each candidate gene-set was evaluated for its process by tests in two methodological arms (Fig 1 see ‘Evaluation framework’ in the Methods). In the DepMap arm, a test asks whether the baseline gene-set score differs between cell lines carrying a genetic driver alteration linked to the process and wild-type lines, or tracks a continuous cell-line feature. In the drug response arm, a test asks whether the compounds of a drug class acting on the process change the gene-set score more than all other compounds, in Tahoe-100M and in the proprietary atlas. Each test gives an AUC oriented to the expected direction; the tests are combined into one value per dataset, and these into a validation call and an aggregate AUC used for ranking (see ‘Validation rule and final selection’).

**Figure 1.**
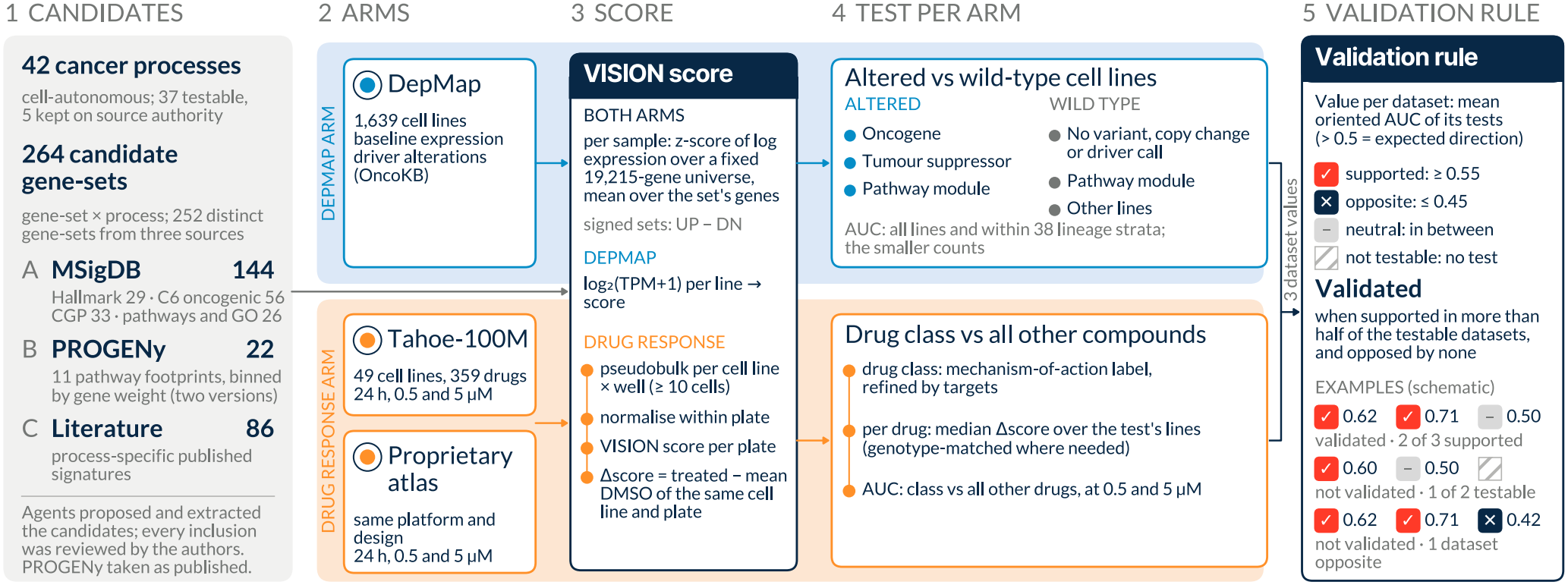
Evaluation framework. Candidate gene-sets for 42 cell-autonomous cancer processes were collected from MSigDB, PROGENy and published signatures (252 gene-sets, 268 gene-set and process pairs, 264 ranked) and scored with VISION in DepMap cell lines and in drug-treated cell lines of Tahoe-100M and the proprietary atlas (those with a DepMap match: 49 and 47 lines). In the DepMap arm, a test compares driver-altered with wild-type lines, across all lines and within lineage strata, and keeps the smaller of the two AUCs. In the drug response arm, a test compares the score changes of the drugs in a class with those of all other drugs, at 0.5 and 5 µM. Each dataset gives one value per gene-set, the mean oriented AUC of its tests; a gene-set is validated for its process when more than half of its testable datasets support it (≥ 0.55) and none opposes it (≤ 0.45). Five processes have no test; the four metabolic ones are kept on source authority, and Hedgehog awaits validation data.

The tests that count toward validation for each process, with their features, drug classes, cell-line subsets and expected directions, are listed in Table 1. For example, the p53 pathway is tested in DepMap by comparing 852 cell lines with strict bi-allelic TP53 loss to 578 TP53 wild-type lines, and in Tahoe-100M by comparing 19 DNA-targeting chemotherapy drugs with 340 other drugs in the 15 TP53 wild-type lines (Table 1); glucocorticoid receptor agonists are tested only in the drug response atlases, and only considering cell lines expressing NR3C1. Of the 37 testable processes, 13 can be tested in both arms, 15 only in DepMap and 9 only in the drug response atlases (Table 1), so a gene-set can be validated on a single arm.

### Circularity grading

Some candidate gene-sets were derived from contrasts similar to those used in our tests, so each gene-set was graded for circularity on each arm that can test its process, from NONE to HIGH, according to how its genes were selected (see ‘Circularity grading’ in the Methods). Of the 268 gene-set and process pairs, 142 were graded NONE on every such arm, while 51 were graded HIGH/ MOD or HIGH on at least one arm. Circularity was more frequent in the drug response arm (37 pairs graded HIGH/MOD or HIGH) than in the DepMap arm (14 pairs).

Circularity mattered most at the top of the rankings: the top-ranked candidate was graded MODERATE or higher in 12 of the 37 tested processes. In 6 of them (p53, RAS / RAF / MEK / ERK, mTORC1, EMT, glucocorticoid response and integrated stress response), a less circular candidate that also validated was eventually selected instead (see ‘Validation rule and final selection’ in the Methods and ‘Evaluation results’ in the Results). As a result, none of the selected gene-sets is graded HIGH, and 29 of the 37 are graded NONE or LOW on every arm; the remaining 8 are graded MODERATE (3) or HIGH/MOD (5).

### Evaluation results

#### Gene-sets selected as optimal

A validated gene-set was found for 34 of the 37 testable processes (Fig 2). The strength of the evidence differs between processes. For 18 processes, the selected gene-set was supported by every dataset that can test it, with at least two testable datasets (for 8 of them, such as HDAC response and unfolded protein response, these are the two drug response atlases); for EGFR and PI3K / AKT, it was supported by both drug response atlases, while DepMap was neutral; and for 14 processes, testable only in DepMap, it rests on that arm alone. No candidate was validated for the remaining three processes: for apoptosis, the top-ranked gene-set was supported in DepMap but opposed in both drug response atlases, while for telomere maintenance and the TFEB lysosome program, each with a single testable arm, the top-ranked gene-set showed no effect beyond the neutral range. The validation rule is deliberately inclusive and relies on AUC thresholds only (see ‘Validation rule and final selection’), so Fig 2 also marks the cells where no counted test reaches nominal significance (p < 0.05), and the drug response cells where every counted drug class has fewer than three drugs, too few for a p-value (for example, the estrogen and cholesterol synthesis tests in Tahoe-100M). These marks do not change the validation calls, but show where the evidence is weaker: for EGFR, for instance, the drug response tests reach nominal significance in only one of the four atlas and dose combinations.

**Figure 2.**
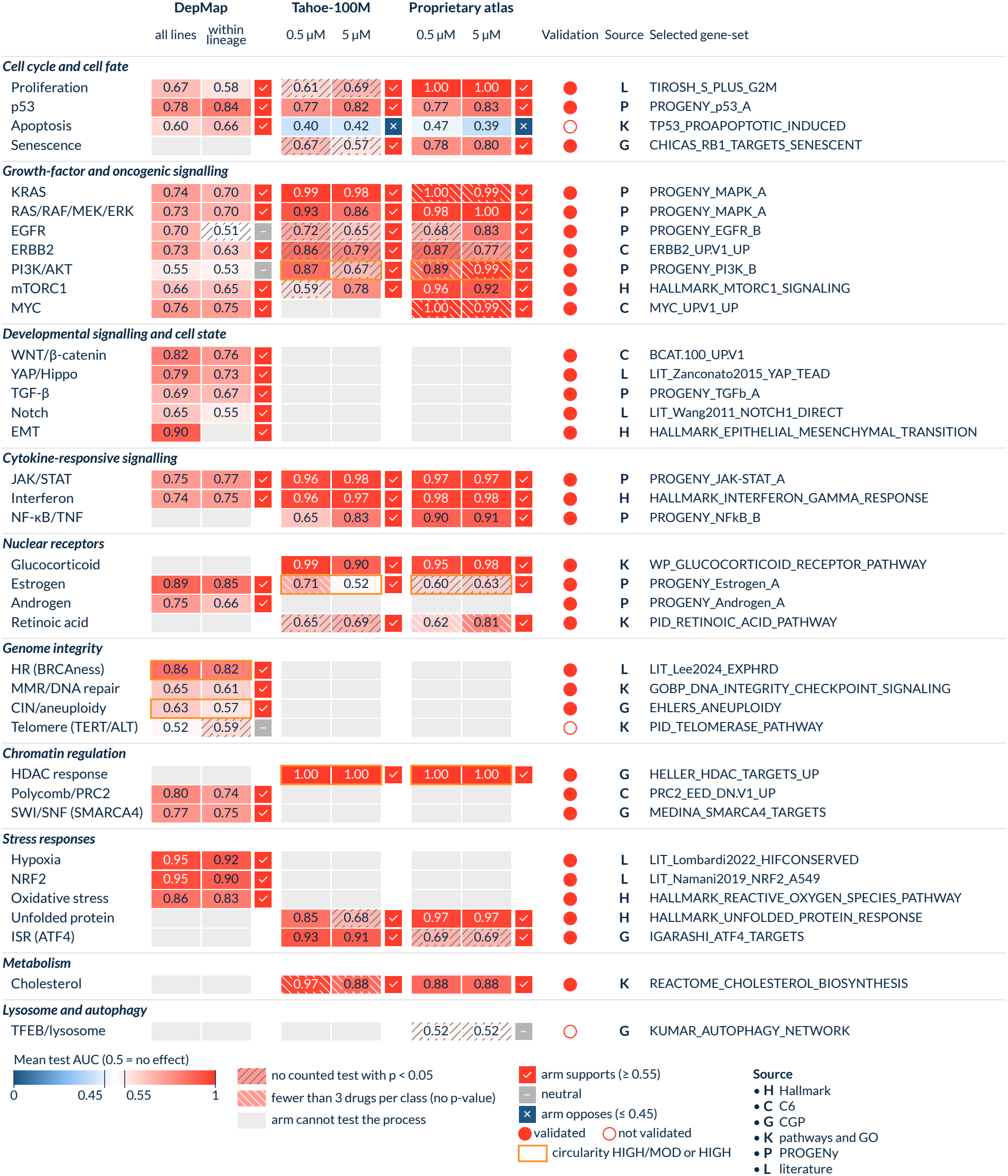
Validation results for the selected gene-set of each process. Selected gene-set for each of the 37 tested processes, grouped as in Table 1. Heatmap cells depict the mean test AUC over the counted tests (0.5, no effect; higher values, the expected direction). DepMap arm: mean AUC over the counted tests across all lines and stratified by lineage (“within lineage”); the validation call uses, for each test, the smaller of the two. EMT compares basal B with other breast lines, so it has no within-lineage AUC. Drug response arm: mean AUC of the counted tests in Tahoe-100M and the proprietary atlas at 0.5 and 5 µM; the arm call uses the mean over the counted tests at both doses. Grey hatching, no counted test in the cell reaches nominal p < 0.05 (within lineage, the lineage-adjusted p); white hatching, every counted drug test in the cell has fewer than three drugs in the class, so no p-value is computed.

The selected gene-sets come from all sources: PROGENy (10 processes), literature, CGP and pathways and GO (6 each), Hallmark (5) and C6 (4) (Supplementary Table S3). Because the sources cover different processes, we compared them within processes. Of the 22 tested processes with a Hallmark candidate, a Hallmark gene-set was selected in 5, validated but ranked below another candidate in 11, and failed validation in 6 (apoptosis, DNA repair, estrogen, Notch, PI3K / AKT and TGF-β), all but apoptosis being validated by another candidate. C6 gene-sets were selected in 4 of the 16 processes with a C6 candidate and failed validation in 2 (EGFR and double-strand-break repair / HR), both validated by another candidate. PROGENy footprints validated in all 13 processes they were assigned to, and were selected in 10. Over all 264 ranked gene-set and process pairs, 188 validated; the share was highest for PROGENy (26 of 26 pairs, from its 22 gene-sets, some of which serve more than one process) and between 61% and 75% for the other sources.

To better understand the scoring and selection process, we will examine four processes in more detail, roughly in order of complexity of results: hypoxia, TP53 pathway, apoptosis, MMR defect and DNA damage response.

#### Detailed example 1: hypoxia

Hypoxia is tested in the DepMap arm only, by comparing the 23 lines with VHL bi-allelic loss, in which HIF is stabilized and the hypoxia response is active at normal oxygen levels, with 1,514 VHL wild-type lines. All five candidate gene-sets validate, with AUCs of 0.90 to 0.95 across all lines and 0.80 to 0.92 within lineage (Fig 3a), and none has a high level of circularity: LIT_Lombardi2022_HIF-CONSERVED and LIT_Ragnum2015_HYPOXIAPCAIN-

**Figure 3.**
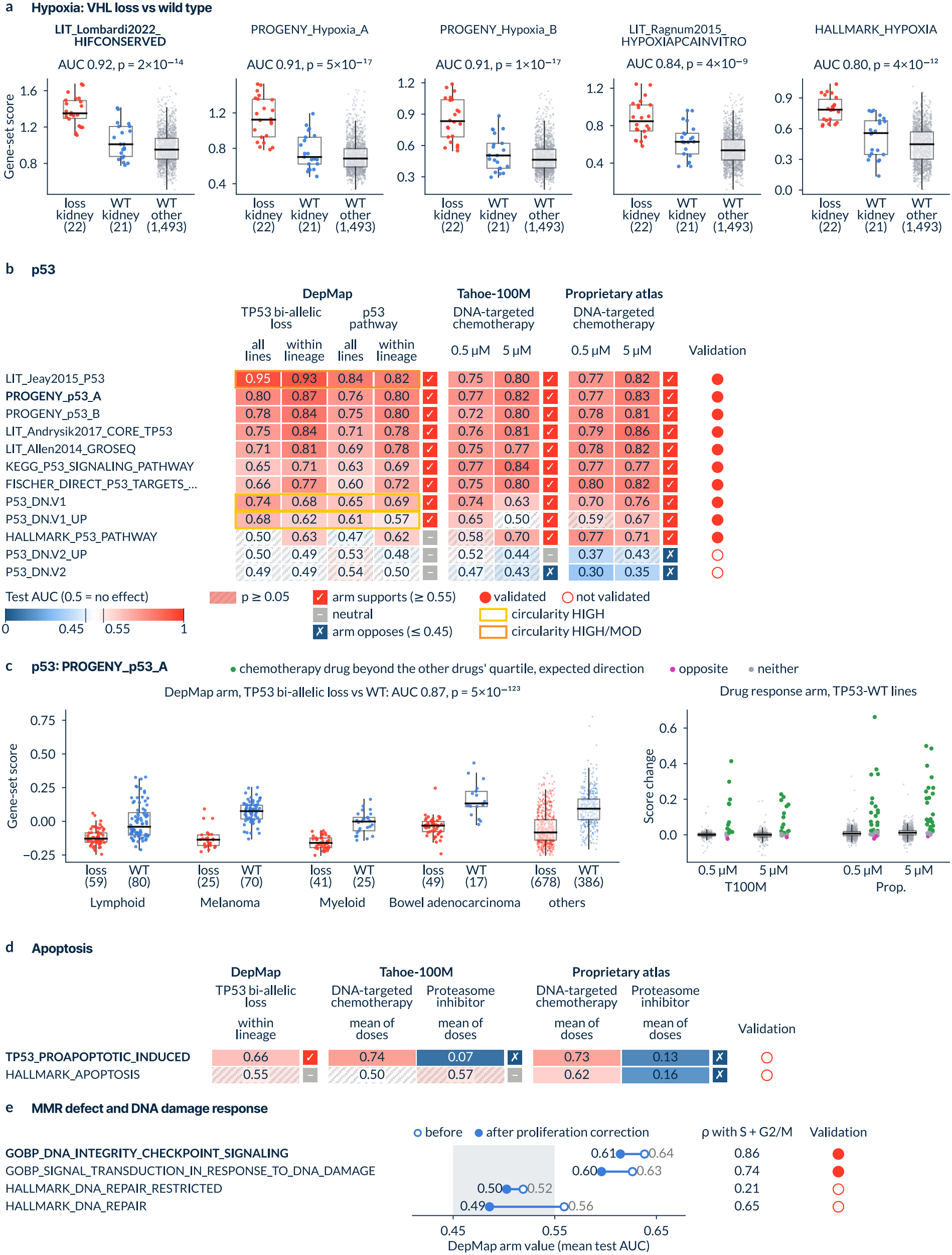
Detailed examples. a, Hypoxia: score of the five candidate gene-sets in kidney lines with VHL bi-allelic loss, wild-type kidney lines and wild-type lines of other lineages. Above each plot, the within-lineage AUC (71% from kidney lines, 29% from one VHL-loss line without a lineage label, not shown) and the lineage-adjusted p-value of the DepMap test. **b**, p53: AUC of each counted test for the 12 candidate gene-sets, ranked by aggregate AUC, with the selected gene-set in bold. The DepMap tests compare lines with TP53 bi-allelic loss or a p53 pathway alteration with wild-type lines, across all lines and within lineage; the drug response test compares DNA-targeted chemotherapy with all other drugs in TP53 wild-type lines, at 0.5 and 5 µM in each atlas. Hatching as in Fig 2. **c**, PROGENY_p53_A, the selected p53 gene-set. Left, DepMap arm: score in lines with TP53 bi-allelic loss and in wild-type lines, for the four lineages that contribute the most line pairs to the within-lineage AUC and for all other lines pooled; AUC and p-value as in a. Right, drug response arm: median score change of each drug across the TP53 wild-type lines; boxes, all other drugs; dots, DNA-targeted chemotherapy drugs. **d**, Apoptosis: test AUCs as in b, with the DepMap test within lineage only (the DepMap arm values in the text are the smaller of the all-lines and within-lineage AUCs) and each drug test as the mean of its two doses (hatched when neither dose reaches p < 0.05). **e**, MMR defect and DNA damage response: DepMap arm value of the four candidates before and after the proliferation correction used in the main analysis (scores residualized on the combined S and G2/M score), and the Spearman correlation ρ of each score with the S and G2/M score across DepMap lines. In a and c, boxes show the median and quartiles, with whiskers to 1.5 times the interquartile range.

VITRO are graded NONE, the two PROGENy sets and HALLMARK_HYPOXIA LOW. For hypoxia, any of the commonly used gene-sets would therefore have served. The selected gene-set, LIT_Lombardi2022_HIF-CONSERVED, ranks first (aggregate AUC 0.92).

22 of the 23 VHL-loss lines are kidney lines, so Fig 3a shows kidney lines separately from the wild-type lines of other lineages. The within-lineage AUC comes 71% from kidney lines and 29% from one VHL-loss line without a lineage label (not shown), since other lineages do not have cell lines in both groups.

#### Detailed example 2: p53 pathway

The p53 pathway has two DepMap tests, comparing lines with TP53 bi-allelic loss (852) or a p53 pathway alteration (1,183) with wild-type lines, and one drug response test per atlas, comparing DNA-targeted chemotherapy with all other drugs in TP53 wild-type lines (Fig 3b). Ten of the 12 candidates validate. The top-ranked set, LIT_Jeay2015_P53 (aggregate AUC 0.83), is graded HIGH/MOD for circularity in the DepMap arm, because it was derived from sensitivity to an MDM2 inhibitor, which is largely confined to TP53 wild-type lines. PROGENY_p53_A ranks second (0.79) and is less circular (LOW in the DepMap arm, MODERATE in the drug response arm), and was selected. PROGENY_p53_A consists of the 100 genes of the PROGENy p53 footprint that responded most consistently across 24 perturbation experiments, each in one or a few cell lines. These experiments include p53 knockout, knockdown and re-expression rather than a comparison of mutant with wild-type lines (hence LOW in the DepMap arm), and six of them used doxorubicin or oxaliplatin, members of the DNA-targeted chemotherapy class (hence MODERATE in the drug response arm). Its support is balanced across arms (DepMap 0.78, Tahoe-100M 0.80, proprietary atlas 0.80): it separates TP53-loss from wild-type lines within each of the main lineages (AUC 0.80 to 0.95), and most DNA-targeted chemotherapy drugs raise it beyond the upper quartile of the other drugs (Fig 3c).

The most widely used gene-sets do less well. HALLMARK_P53_PATHWAY ranks tenth (0.59): the drug response arm supports it (0.64 and 0.74), but the DepMap arm does not (0.49). Of the C6 oncogenic signatures, the two P53_DN.V1 sets validate, but with moderate aggregate AUCs (0.69 and 0.60) and a HIGH circularity grade, since they were derived by comparing TP53-mutant with wild-type cell lines, the contrast of the DepMap test; the two P53_DN.V2 sets do not validate (aggregate AUC 0.46 and 0.44), and the drug response arm opposes them. KEGG_P53_SIGNALING_PATHWAY, a pathway membership list not designed as an expression signature, does better than both (rank 6, aggregate AUC 0.71), mainly through the drug response arm (0.81 and 0.77).

#### Detailed example 3: apoptosis

Neither apoptosis candidate validates (Fig 3d). The process has one DepMap test, TP53 bi-allelic loss against wild-type lines, and two drug response tests per atlas: DNA-targeted chemotherapy in TP53 wild-type lines and proteasome inhibitors in all lines. The top-ranked set, TP53_PROAPOPTOTIC_INDUCED, is supported by the DepMap arm (0.60) and by the chemotherapy test in both atlases (AUC 0.71 to 0.78), but the proteasome inhibitor test opposes it strongly (0.04 to 0.21), so that both drug response arms oppose it (0.41 and 0.43). HALLMARK_APOPTOSIS is neutral in the DepMap arm (0.50) and in Tahoe-100M (0.53) and opposed in the proprietary atlas (0.39), where proteasome inhibitors again lower its score (0.07 and 0.25).

The two drug classes induce apoptosis by different routes: DNA-targeted chemotherapy largely through p53, which activates the transcription of pro-apoptotic genes, and proteasome inhibitors largely through proteotoxic stress. The exploratory BH3-mimetic tests, which act directly on the apoptosis machinery, also lower both scores in most cases (Supplementary Table S4). They were not counted because BH3 mimetics act post-transcriptionally, by binding BCL-2 family proteins, sensitive cells are largely lost by the time of sampling, and Tahoe-100M contains only one such drug.

#### Detailed example 4: MMR defect and DNA damage response

For most processes, the proliferation correction was a separate, confirmatory analysis (see ‘Proliferation sensitivity analysis’). For DNA repair it is part of the main analysis, because DNA repair is closely coupled to DNA replication: the four candidate gene-sets correlate with inferred proliferation in DepMap (Spearman ρ 0.21 to 0.86 with the S and G2/M score), so their DepMap tests use scores corrected for it (Fig 3e). The DepMap arm has two tests: lines with an altered MMR module (49) against wild-type lines (1,263), and the correlation with the MSI (Microsatellite Instability) score across 1,639 lines.

HALLMARK_DNA_REPAIR would validate without inferred proliferation correction (DepMap arm value 0.56), but after correction, the within-lineage AUC of the MMR module test drops from 0.58 to 0.46, the arm value to 0.49, and the set no longer validates. The two Gene Ontology sets correlate even more strongly with proliferation (ρ 0.74 and 0.86), yet keep most of their signal (arm value 0.63 to 0.60 and 0.64 to 0.61) and validate; GOBP_DNA_INTEGRITY_CHECKPOINT_SIGNALING, graded NONE for circularity, was selected. HALLMARK_DNA_REPAIR_RESTRICTED, generated by removing the genes assigned preferentially to S phase, correlates much less with proliferation (ρ 0.21, against 0.65 for the full set) but does not validate with or without the correction (0.52 and 0.50).

### Specificity controls

#### Proliferation sensitivity analysis

A gene-set whose score explains nothing beyond inferred proliferation is not informative about its process: any drug or genetic alteration that changes proliferation would appear to act on it. We therefore regressed out the inferred S and G2/M phase scores separately, to account for phase-specific effects, and re-evaluated every candidate gene-set of the processes concerned. Correcting for inferred proliferation changes few validation results (Fig 4). Of the 25 processes whose selected gene-set correlates (|r| > 0.25) with the inferred S-phase or G2/M score, or with their combined score, 24 have a validated selected gene-set, and 23 of these remain validated after the correction. Arm values change little: the median absolute change is 0.01, 90% of the 45 arm values change by 0.03 or less, and only one by more than 0.1. Across all 169 candidate gene-sets of these processes, 119 are validated after the correction, against 126 before; the top-ranked candidate changes in four processes, and in two of them (integrated stress response and senescence) the new top-ranked set is already the selected one.

**Figure 4.**
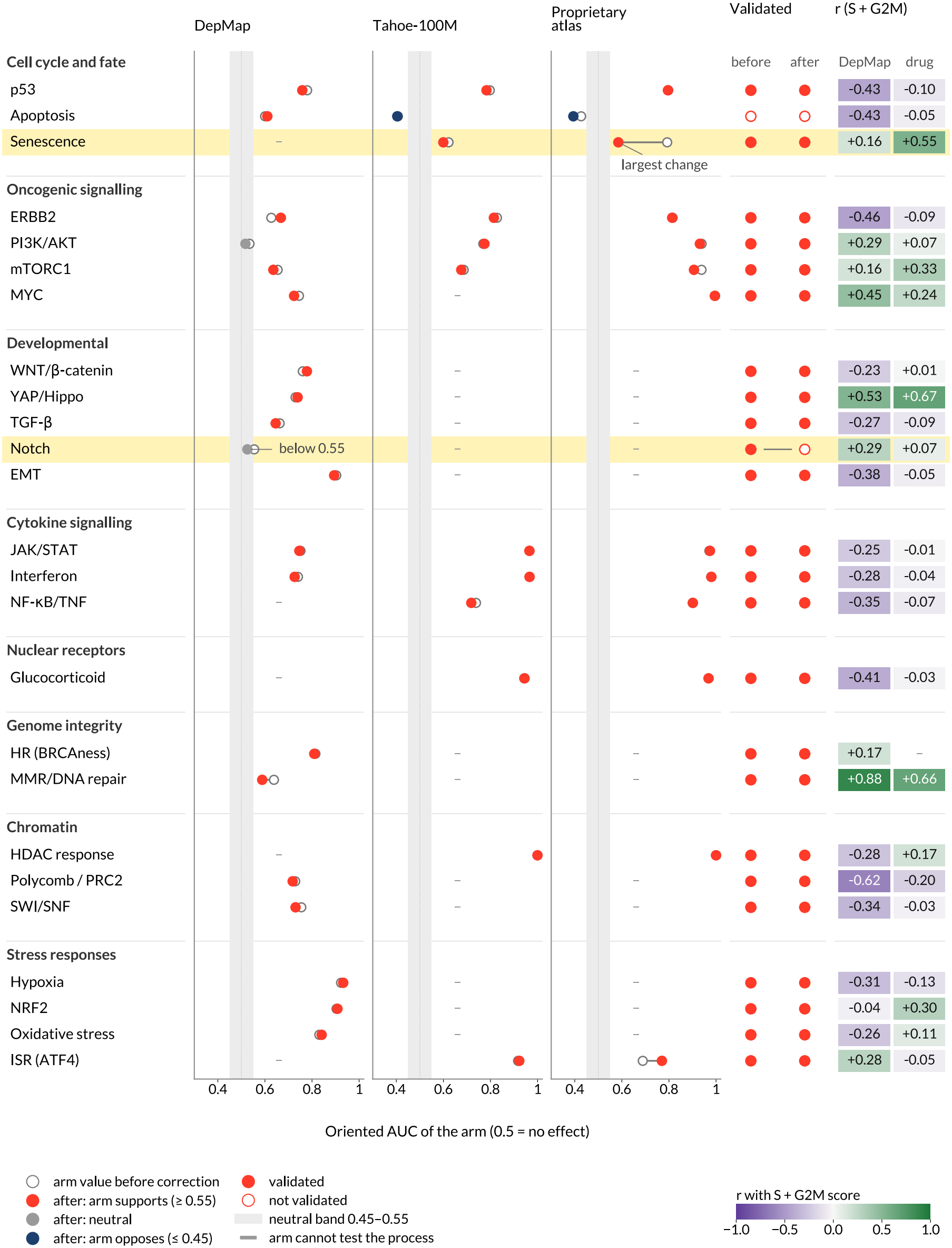
Proliferation sensitivity analysis. Selected gene-set of each of the 25 processes whose selected gene-set correlates (|r| > 0.25) with the inferred S-phase or G2/M score, or with their combined score, grouped as in Table 1. For each arm, the arm value before and after regressing the gene-set scores on the Tirosh S and G2/M scores (see ‘Proliferation sensitivity analysis’ in the Methods). Validated, the validation call before and after the correction. r, Pearson correlation of the selected gene-set with the combined S and G2/M score, at baseline in DepMap and for drug-induced changes (mean over both atlases and doses). Yellow-shaded, Senescence and Notch, discussed in the text.

Two processes stand out. For Notch, the selected gene-set LIT_Wang2011_NOTCH1_DIRECT was already borderline before the correction (DepMap arm 0.555, just above the 0.55 threshold) and falls just below it afterwards (0.526). For senescence, the proprietary atlas shows the largest change of any arm (0.79 to 0.58): the drug-induced changes of the selected gene-set correlate with those of the proliferation score (r = 0.55), and four of the five validated candidates lose validation, while the selected gene-set, CHICAS_RB1_TARGETS_SENESCENT, remains validated. For DNA repair, the correction is part of the main analysis (see ‘Detailed example 4′).

#### Performance compared to randomly-sampled gene-sets

A gene-set could pass the validation tests for reasons unrelated to its specific genes, for instance because a drug response moves many different genes in the same direction. To test whether validation is a specific property of each signature, we compared every candidate with random gene-sets drawn in three ways and evaluated in the same way: genes sampled uniformly or with Hallmark weighting, matched to the candidate in size, structure and expression level, and real MSigDB gene-sets of similar size.

Candidate gene-sets pass the validation rule far more often than random gene-sets matched to them (Fig 5a): 71% of the 264 candidates validate, against a median of 19% of matched random gene-sets with uniformly sampled genes, 26% with Hallmark-weighted genes and 25% for real MSigDB gene-sets of similar size; under the stricter validation thresholds, 62% against 11 to 18%. The comparison is harder for the selected gene-sets, because the top-ranked random gene-set of a process is the best of as many random gene-sets as the process has candidates: 92% of the selected gene-sets validate, against a median of 65 to 70% of the top-ranked random gene-sets (86% against 46 to 51% under the stricter thresholds).

**Figure 5.**
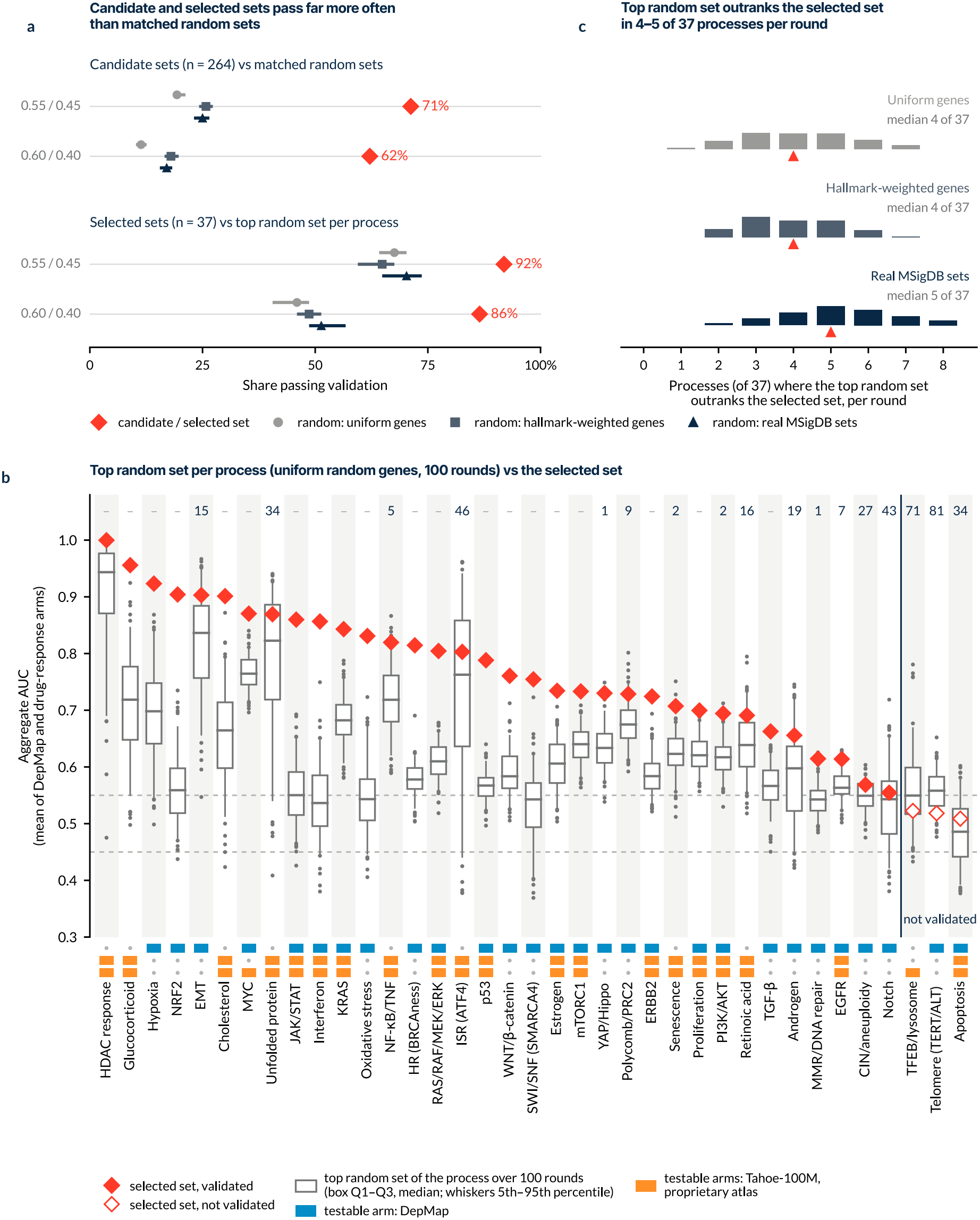
Performance compared to randomly-sampled gene-sets. a, Share of gene-sets passing the validation rule (0.55 / 0.45) and its stricter version (0.60 / 0.40): the 264 ranked gene-set × process pairs against their matched random counterparts, and the selected gene-sets of the 37 tested processes against the top-ranked random gene-set of each process, for the three ways of sampling random gene-sets (median and interquartile range over 100 rounds). **b**, Aggregate AUC of the selected gene-set of each process and of the top-ranked random gene-set of that process over 100 rounds of uniform sampling; numbers above the boxes, rounds in which the random gene-set outranks the selected one. **c**, Number of processes per round in which the top-ranked random gene-set outranks the selected gene-set, for each way of sampling.

A random gene-set outranks the selected gene-set in a median of 4 to 5 of the 37 processes per round, depending on the sampling (Fig 5c), and in 2 to 3 of the 34 processes with a validated gene-set. Under uniform sampling, the selected gene-set is never outranked in 20 processes (Fig 5b). Random gene-sets outrank the selected gene-set in a sizeable fraction of sampling rounds for telomere maintenance (81 of 100 rounds), the TFEB lysosome program (71), the integrated stress response (46), Notch (43), apoptosis (34) and unfolded protein response (34). Telomere maintenance, the TFEB program and apoptosis have no validated gene-set. Notch’s selected gene-set is borderline (aggregate AUC 0.555).

The validation rule is therefore an inclusive threshold, which random gene-sets pass more often for some processes, in particular those tested by broad drug responses, but in most processes the selected gene-set outperforms the random ones in most rounds (results for Hallmark-weighted and MSigDB sampling in Supplementary Figure S2).

#### Drug-class specificity analysis

Validation asks whether a gene-set separates its cognate drug class from all other drugs. It does not ask whether other drug classes move the gene-set as much, or whether the drug class moves other gene-sets as much; a broad response, such as that to cytotoxic drugs, could pass validation without being specific. We therefore scored the selected and validated gene-sets, for the processes with a cognate drug class, against the drug classes used in the drug response validation tests (Fig 6). We asked whether each gene-set separates its cognate drug class better than other drug classes (row ranks), and whether each drug class is separated better by its cognate gene-set than by other gene-sets (column ranks). For the row ranks, the competing drug classes also include the annotated mechanism-of-action classes not shown in Fig 6 (see ‘Drug-class specificity analysis’ in the Methods).

**Figure 6.**
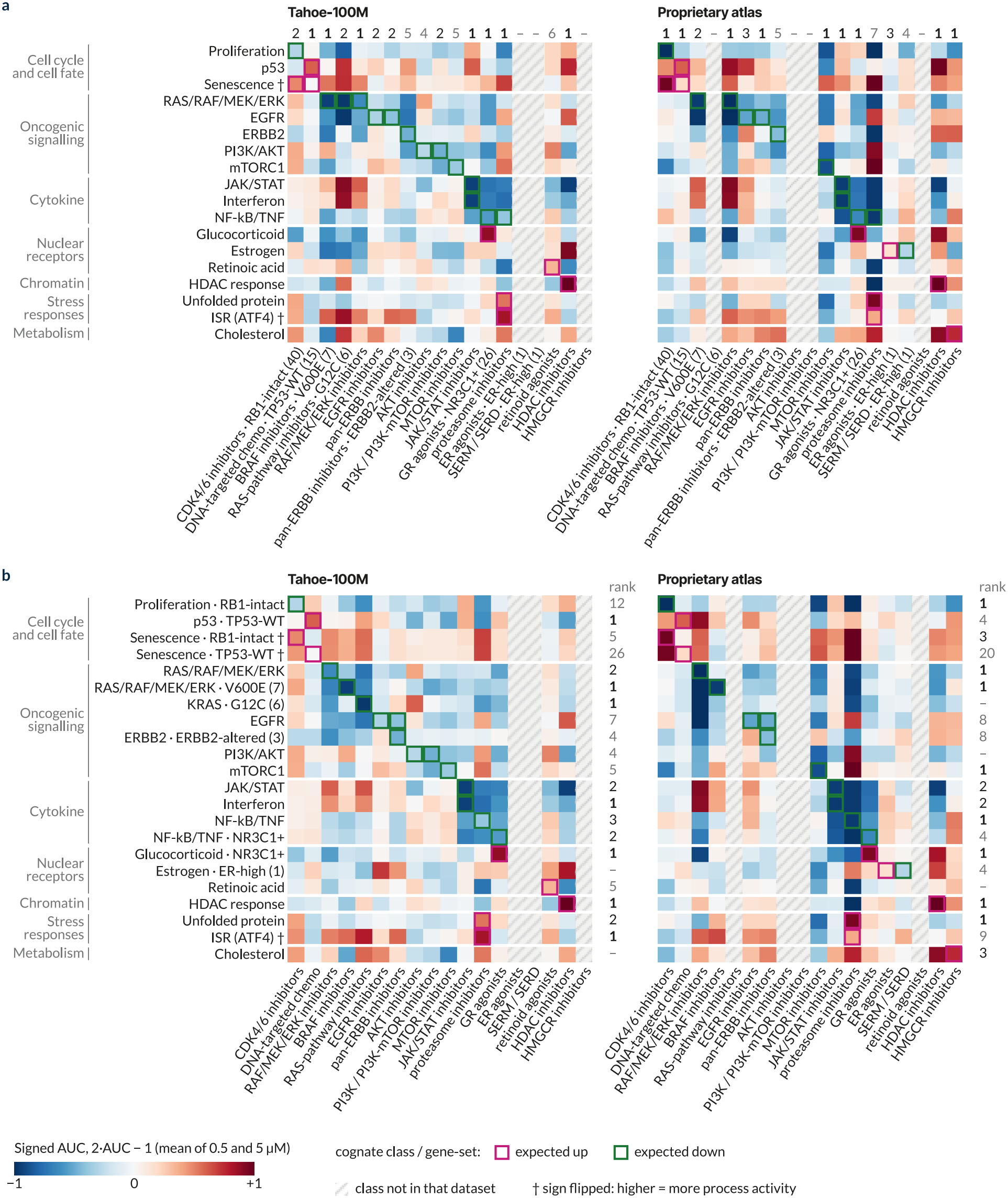
Drug-class specificity. Signed AUC (2·AUC − 1, mean of 0.5 and 5 µM) of each drug class against all other drugs, for the selected and validated gene-set of each process with a cognate drug class, in Tahoe-100M and the proprietary atlas; outlined, the cognate classes of each gene-set (its counted drug response tests). **a**, Column ranks: each column is a drug class on the cell lines of its test (line subset and number of lines when not all lines), with every gene-set scored on those lines; numbers above, rank of the column’s cognate gene-set among the other gene-sets by deviation from 0.5. **b**, Row ranks: each row is a gene-set on the cell lines of one of its tests (tagged when a line subset), with every class scored on those lines; numbers on the right, rank of the cognate class among all competing drug classes, including the mechanism-of-action classes not shown. Ranks are computed on the mean of the two doses; for a row or column with more than one cognate pair, the best rank is shown.

For each gene-set, its cognate drug class is usually among the drug classes it separates best (row ranks; Fig 6b shows them on the dose-averaged AUC): the median rank of the cognate class among 45 to 62 competing classes is 2 at 0.5 µM (in both atlases), whereas at 5 µM it is 4.5 in Tahoe-100M and 2 in the proprietary atlas, against 24.5 to 32 with shuffled class labels (p = 0.01). Under the selection-matched null, which replaces each selected gene-set with the top-ranked random gene-set for its process, the median rank is 6 to 13, and the selected gene-sets do better in every atlas and dose (p ≤ 0.02), except in Tahoe-100M at 5 µM against real MSigDB gene-sets (p = 0.06).

Conversely, each drug class is usually separated better by its cognate gene-set than by the other selected gene-sets (column ranks; Fig 6a, on the dose-averaged AUC): the median rank of the cognate gene-set is 1 in the proprietary atlas (at both doses), whereas in Tahoe-100M it is 1.5 at 0.5 µM and 4 at 5 µM, against about 15 with shuffled class labels (p = 0.01). Under the selection-matched null, the median rank is 4 to 9, and the selected gene-sets do better in every atlas and dose (p = 0.01), except in Tahoe-100M at 5 µM (p = 0.08 to 0.19).

Specificity is weakest for senescence on TP53 wild-type lines, where DNA-targeted chemotherapy moves the selected gene-set little (signed AUC 0.01 in Tahoe-100M and 0.20 in the proprietary atlas) and ranks 26th and 20th among the competing classes, and for the EGFR, ERBB2, proliferation and integrated stress response gene-sets in one or both atlases (row ranks 7 to 12 in Fig 6b). The estrogen row rests on a single ER-high cell line, in the proprietary atlas only.

The noncognate heatmap cells with the largest absolute values point to shared programs. MAPK-pathway inhibitors lower PROGENY_EGFR_B about as much as PROGENY_MAPK_A (signed AUC −0.97 to −1.00 for RAF / MEK / ERK and BRAF V600E inhibitors in the proprietary atlas and KRAS G12C inhibitors in Tahoe-100M), consistent with an EGFR footprint read largely through MAPK output, and they are its strongest competitors in the row ranks; they also raise the JAK / STAT and interferon-γ gene-sets (up to 0.92). HDAC inhibitors lower PROGENY_JAK-STAT_A (−0.93 in both atlases) and raise PROGENY_p53_A (0.76 and 0.96). Proteasome inhibitors move most gene-sets strongly in the proprietary atlas (|signed AUC| > 0.9 for 10 gene-sets), a broad response that makes them a frequent top competitor in the row ranks.

#### MOA separation performance compared to all gene-sets

Across both atlases and doses, the 37 signatures separated MOA classes similarly to the 37 whitened principal components of all gene-sets, and better than all gene-sets (Fig 7a). With five nearest neighbours, for example, the signatures and the components enriched same-MOA neighbours to a similar extent in both atlases and at both doses, and both more than all gene-sets (log odds ratio above the null: about 0.6 to 0.9, against 0.55 to 0.71). The same held across neighbourhood sizes: the signature curve stayed close to the component curve, sometimes above and sometimes slightly below it, and lay above the all-gene-set curve almost everywhere. All three feature spaces exceeded the within-plate null at every neighbourhood size (p = 0.001, the smallest attainable value).

**Figure 7.**
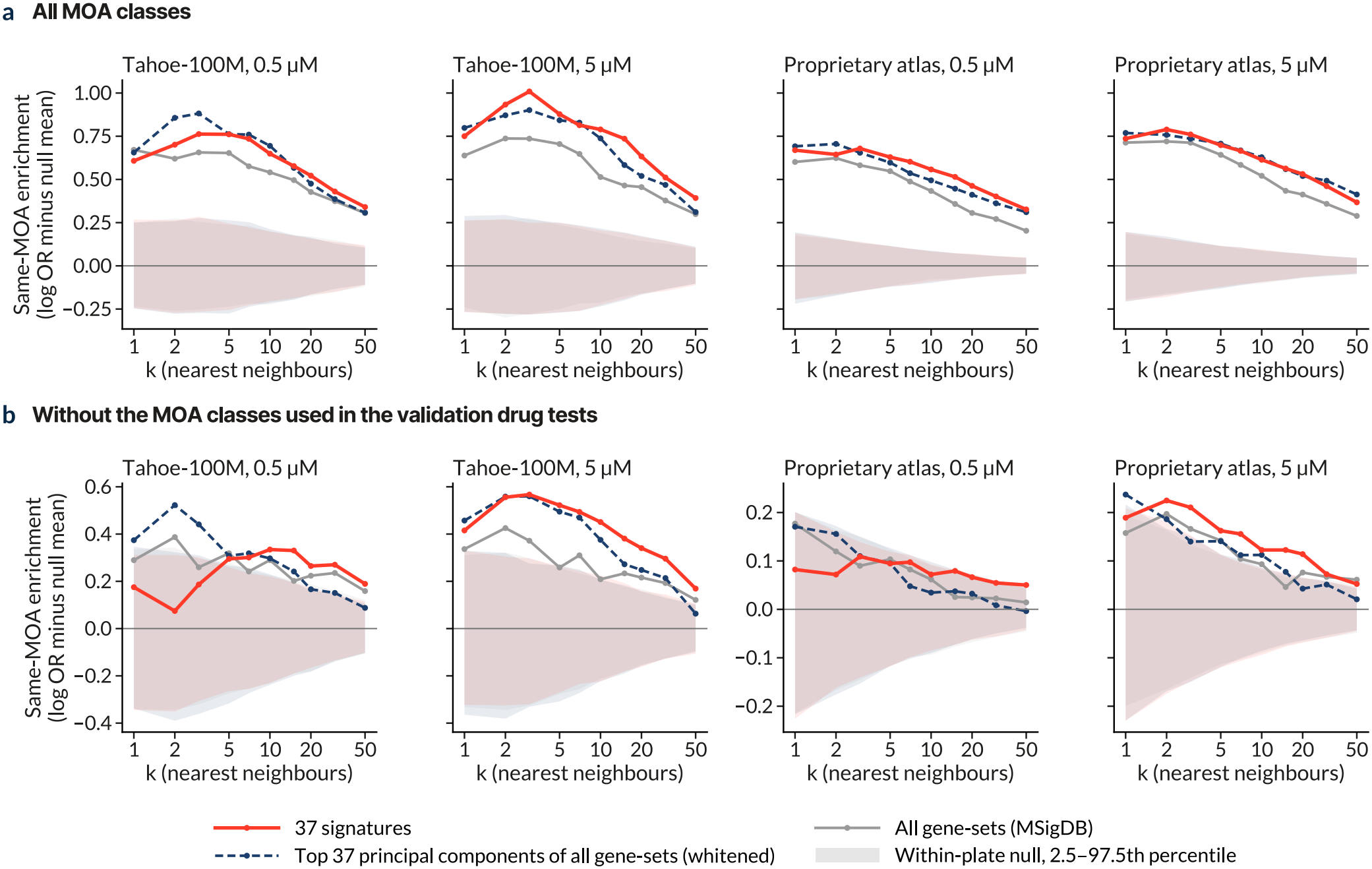
The 37 signatures separate drug mechanisms of action similarly to an equally compact summary of all gene-sets. Same-MOA enrichment among the k nearest neighbours of each drug (Mantel–Haenszel pooled log odds ratio minus the mean of its within-plate null) against k, for the 37 signatures (red), the top 37 whitened principal components of all MSigDB gene-sets (dark blue, dashed) and all MSigDB gene-sets (grey), in Tahoe-100M and the proprietary atlas at 0.5 and 5 µM. Shaded bands: 2.5th to 97.5th percentile of each feature space’s within-plate null (1,000 shuffles of the MOA labels within plates), shifted by the same mean; a curve above its band exceeds that null. a, All MOA classes. b, After removing the MOA classes used in the validation drug tests (see ‘MOA separation performance compared to all gene-sets‘). The y axes are shared within row a and within each atlas in row b.

Removing the MOA classes used in the validation drug tests lowered MOA separation for every feature space (Fig 7b): these classes, mostly kinase inhibitors, nuclear receptor ligands, HDAC inhibitors, proteasome inhibitors and DNA-targeting chemotherapies, are the most separable, and the largest remaining classes are broad and / or expected to produce a less clear transcriptomics response in cancer cell lines. On the remaining drugs the signatures still performed similarly to or better than the components and all gene-sets, except for the closest neighbours (k = 1 to 3) at 0.5 µM. Evidence against the null was weaker on this reduced set: at 5 µM all three feature spaces exceeded the within-plate null at nearly every k, whereas at 0.5 µM in the proprietary atlas the remaining classes were barely separable by any of them (within-plate p ≤ 0.05 at 5, 1 and 2 of 10 values of k for the signatures, the components and all gene-sets).

Together, these results show that the 37 signatures capture the drug response effectively, and they are not inferior to a much larger gene-set collection.

### Validated signatures for agentic analysis through the Tara plugin

AI agents increasingly analyze transcriptomic data such as drug-response atlases (e.g. Tahoe-100M) and baseline cell-line profiles (e.g. DepMap). To read out a process, they typically pick a gene-set by its name and take its score at face value. The name, however, is a hypothesis about what the gene-set measures, and for six processes, among them PI3K / AKT, the Hallmark set failed our validation analysis. Careful reasoning within one analysis does not protect against this: finding out which gene-set measures a process takes a systematic validation across datasets, such as the one presented here, which an agent cannot repeat for every question; without it, an analysis can be internally sound and still rest on a gene-set that does not measure the process it is named after. We asked the same agent (Claude Opus 5.5) a question built on the PI3K / AKT example from the Introduction three times in each of two configurations (Fig 8a). In one, the agent could see the expression scores and choose a gene-set by name. In the other, it could also ask which gene-set had been selected for PI3K / AKT and see the evidence for that choice (Table 1 and Supplementary Table S4). The comparison changed both the plugin version and the information returned by the server (see Methods).

**Figure 8.**
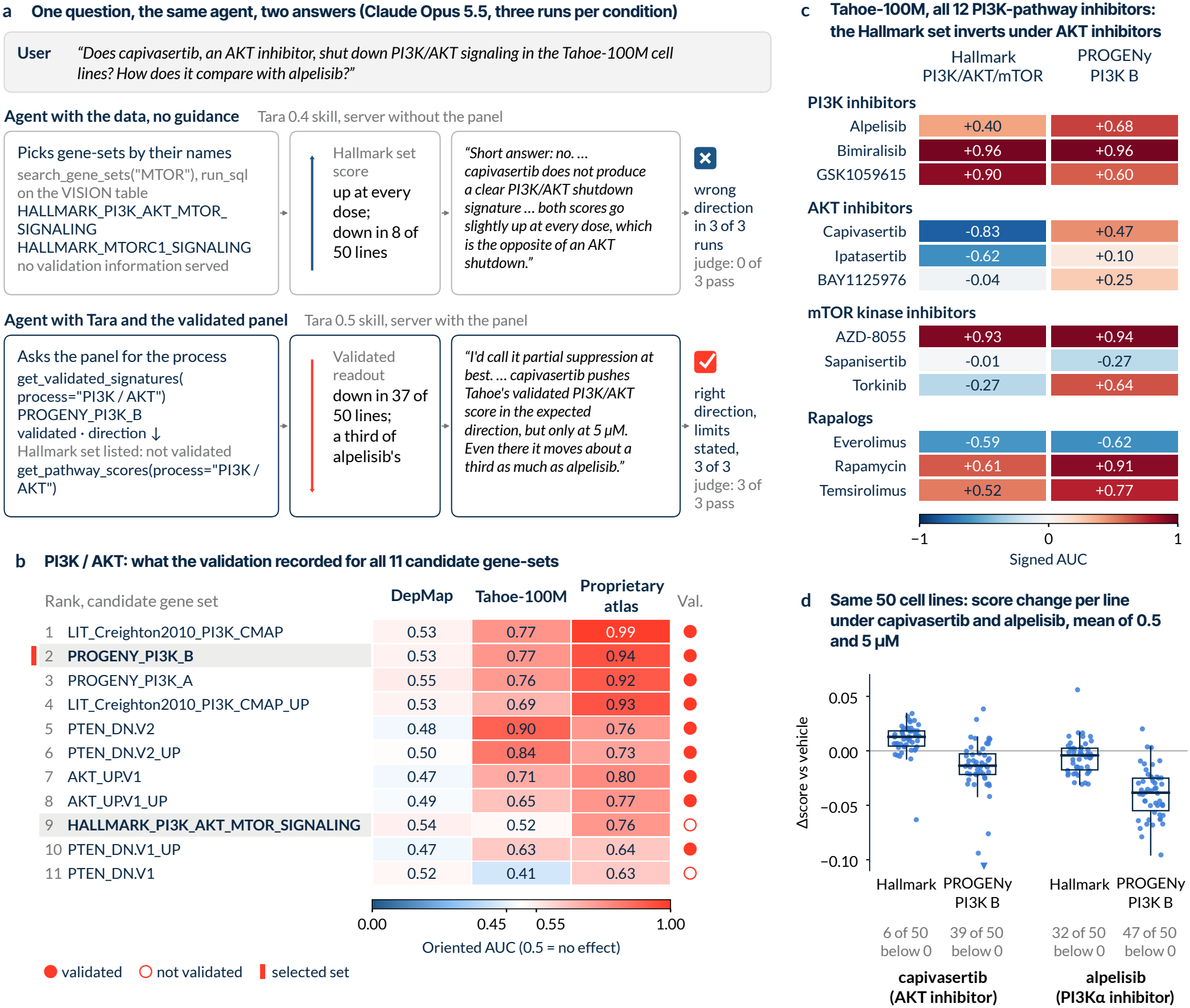
An agent’s reading of PI3K / AKT inhibition by capivasertib, without and with the selected gene-sets. **a**, The same question asked of the same agent (Claude Opus 5.5), three runs per condition; quotes are verbatim excerpts of one run, verdicts cover all three. **b**, Validation record for all 11 PI3K/AKT candidate gene-sets, in rank order. Tiles show mean oriented AUC by evidence arm; values ≥0.55 support and ≤0.45 oppose validation. Filled and open circles denote validated and nonvalidated sets, respectively; red marks the selected readout. **c**, Oriented signed AUC (2 × AUC − 1, oriented so that positive values mean lower scores under the inhibitor, the expected direction) for each of 12 PI3K-pathway inhibitors versus the other Tahoe-100M drug units, shown by inhibitor class and gene-set. **d**, Per-cell-line VISION score changes relative to vehicle for the Hallmark set and PROGENY_PI3K_B under capivasertib and alpelisib, averaged across 0.5 and 5 µM. Each dot is one cell line; counts below the boxes show how many of the 50 lines had lower scores.

We asked whether capivasertib, an AKT inhibitor, shuts down PI3K / AKT signalling in the Tahoe-100M cell lines, and how it compares with alpelisib, a PI3Kα inhibitor. Without the selected gene-sets, the agent chose HALLMARK_PI3K_AKT_MTOR_SIGNALING based on its name in all three runs, found its score slightly above vehicle at every dose (below vehicle in only 8 of 50 lines at 5 µM), and concluded that capivasertib does not inhibit the pathway; one run described the rise as “the opposite of an AKT shutdown”. The analyses were thorough, with 20 to 24 tool calls per run, marker genes and phenotypes, yet all three reached a conclusion that the selected gene-set contradicts.

With the panel available, all three runs queried Tara by process, received the selected gene-set, PROGENY_PI3K_B, with its expected direction and evidence and with the Hallmark set marked as not validated, and answered that capivasertib modestly lowers the PI3K / AKT score: in 37 of 50 lines at 5 µM, about a third as much as alpelisib (49 of 50 lines). They also reported the limits of the selected gene-set, such as its neutral DepMap arm.

The validation record shows why PROGENY_PI3K_B was selected over the name-matched Hallmark set (Fig 8b). In the single-drug comparison, the Hallmark set moved opposite to expectation under capivasertib and ipatasertib (oriented signed AUC −0.83 and −0.62), while PROGENY_PI3K_B stayed positive (+0.47 and +0.10; Fig 8c). Averaged over 0.5 and 5 µM, capivasertib lowered the Hallmark score in 6 of 50 lines and the PROGENY_PI3K_B score in 39 of 50; for alpelisib the corresponding counts were 32 and 47 (Fig 8d). A plausible explanation is the known feedback after AKT inhibition (Chandarlapaty et al., 2011), which would make a gene-set built from pathway components rise while one built from the pathway’s transcriptional output falls.

## Discussion

### Limitations

Our evaluation is limited in several ways. First of all, the scope is limited by design to cell-autonomous processes in cancer cell lines in vitro; neither the tumour microenvironment nor tumours were assessed, and gene-sets may behave differently there. The evidence used for validation was deliberately limited to two data types, baseline expression and drug response, in three atlas-scale datasets. Genetic perturbation data (knockdown, knockout or overexpression) were not used, because many of the gene-sets were derived from such experiments.

The drug responses were profiled at a single time point, 24 hours, so that earlier and later programs are missed; however, where possible we chose drug classes suited to this time point, for example DNA-targeted rather than microtubule-targeted chemotherapy for the p53 pathway and apoptosis. Processes regulated largely post-transcriptionally, such as apoptosis, may not be effectively captured by a transcriptomic signature.

The tests were reasonable and practical choices rather than exhaustive ones. The genetic drivers, drug classes and cell line subsets were chosen per process, and some alterations are not captured: for example, cell lines in which a tumour suppressor is silenced by promoter methylation count as wild-type. We assumed that all cell lines respond to a drug class, and restricted a test to a cell line subset only in clear cases (e.g. BRAF V600E inhibitors, or DNA-targeted chemotherapy for the p53 pathway in TP53 wild-type lines), which can dilute responses confined to fewer lines. Some tests are thin: the estrogen tests rest on the single ER-high cell line of each atlas, several drug classes have fewer than three drugs, and the mechanism-of-action annotation of the drugs, although curated, is not error-free. Circularity was minimized but cannot be fully excluded: the grades rely on the facts recorded for each gene-set, and some founder gene-sets of the Hallmark collection are no longer available. The search for literature gene-sets was reasonably deep but not exhaustive.

Gene-sets were scored with a single method, VISION; although, in our experience, VISION performs well for this task, we did not explicitly assess other self-contained scoring methods. Competitive enrichment methods such as GSEA ask a different question (Goeman & Bühlmann, 2007; Reimand et al., 2019). PROGENy footprints were sliced into unweighted gene bins, because VISION and most gene-sets are unweighted; a fully weighted PROGENy score may perform even better.

Finally, the validation rule is inclusive by design, and random gene-sets can perform reasonably well against it in absolute terms: the top-ranked random gene-set of a process passes the rule in a median of 65 to 70% of the processes. The selected gene-set nonetheless usually comes out on top, as a random gene-set outranks it in a median of only 4 to 5 of the 37 processes per sampling round (Fig 5). This should be kept in mind when using the selected gene-sets.

### Conclusions

Widely used gene-sets do not always track their process: Hallmark gene-sets failed validation in 6 of the 22 processes with a Hallmark candidate, and C6 gene-sets in 2 of 16, although another candidate validated in all of these processes except apoptosis. PROGENy footprints validated in all 13 processes they were assigned to. They are built from the downstream transcriptional response to many perturbations rather than from pathway members, and in the PI3K / AKT example the two kinds of gene-set move in opposite directions under AKT inhibition. PROGENy covers few pathways, however, so literature and CGP gene-sets remain necessary.

The selected gene-set of a process is the best candidate under our framework, but near-ties are common and the evidence differs between processes; users should also consider the arm values of the selected gene-set and of its alternatives, which are ranked in Supplementary Table S3.

Because drug response is often driven largely by effects on proliferation (Szalai et al., 2019), we tested whether validation depends on inferred proliferation. It rarely does: after a deliberately conservative correction, 23 of the 24 validated selected gene-sets concerned remain validated, the exception (Notch) being borderline before the correction, and arm values change little.

Selected gene-sets usually respond most to their cognate drug classes, but some drug classes move several gene-sets, such as MAPK-pathway inhibitors (the EGFR footprint), HDAC inhibitors (JAK / STAT and p53) and proteasome inhibitors (most gene-sets). A change in one gene-set is therefore best read against the whole panel.

The validation relies on drugs with established mechanisms of action profiled in the same atlases, so using the selected gene-sets to read out these drugs may seem circular. Their intended use, however, is to interpret new drugs and other perturbations. Since the tests are defined on drug classes and genetic drivers rather than on single drugs, and validation requires agreement between independent arms and atlases, we expect the selected gene-sets to remain informative in these applications.

Taken together, the selected gene-sets constitute a compact and biologically grounded set of features to interpret transcriptomic responses to drugs and other perturbations relevant to oncology, each with a known expected direction and documented evidence.

The framework (two arms, circularity grading, the proliferation sensitivity analysis, the comparison with random gene-sets and the drug-class specificity analysis) can be applied to new gene-sets, processes or perturbation atlases. As AI agents increasingly perform genomics analyses, validated gene-sets with their expected direction and evidence should be available to them as tools; we plan to make this panel available through Tara for that purpose. Future work could extend the evaluation to time courses, other scoring methods, weighted PROGENy scores, additional processes, and genetic perturbation or in vivo data.

## Methods

### Data sources

#### MSigDB

MSigDB gene-sets were taken from release 2026.1 (human, gene symbols) (Liberzon et al., 2015; Subramanian et al., 2005), downloaded from the Broad Institute repository (https://data.broadinstitute.org/gsea-msigdb/msigdb/release/2026.1.Hs/) and checked against the published md5 checksums. We used the Hallmark collection (H; 50 gene-sets), the oncogenic signature collection (C6; 189), the curated canonical pathways (C2:CP; 4,115, including KEGG, Reactome, WikiPathways and PID) and chemical and genetic perturbations (C2:CGP; 3,555), and the Gene Ontology collection (C5:GO; 10,490), from which only the biological-process gene-sets (7,538) were considered as candidates. Gene-set descriptions and source publications, used for the agentic triage of CGP gene-sets, came from the metadata files of the same release (msigdb.v2026.1.Hs.json and msigdb_v2026.1.Hs.xml).

#### DepMap cancer cell lines: gene expression, genetic variants, metadata

Baseline cell-line data came from the DepMap 26Q1 release (Arafeh et al., 2025): gene expression (OmicsExpressionTPMLogp1HumanProteinCodingGenes; log2(TPM+1) of protein-coding genes), somatic mutations (OmicsSomaticMutations), gene-level copy number relative to the ploidy of each line (OmicsCNGeneWGS; lines without a whole-genome profile were filled from the whole-exome profile, OmicsCNGeneMC_WES), genome-wide features (OmicsGlobalSignatures: MSI score, ploidy, whole-genome doubling, chromosomal instability, aneuploidy and loss-of-heterozygosity fraction), gene fusions (OmicsFusionFiltered) and additional cell line metadata (Model.csv: lineage, subtype and sex). For each cell line, the default expression profile was used (IsDefaultEntryForModel); when a cell line had more than one default whole-exome profile, the one matching the cell line model condition of the expression profile was used, otherwise the first. Gene-set scores were computed for all 1,719 cell lines with an expression profile; the DepMap arm used the 1,639 cell lines that also had a copy-number profile (none of the 80 excluded cell lines was profiled in the drug-response atlases). Lineage was coded as 30 collapsed lineages derived from the DepMap lineage and subtype annotations (OncotreeLineage, OncotreeSubtype); a line can carry more than one label (e.g. adenocarcinoma and bowel), and within-lineage comparisons use the combination of labels as the stratum (38 strata). Driver alterations derived from these data are described in ‘Genetic driver definitions’.

#### Tahoe-100M drug response transcriptomics atlas

Tahoe-100M (Zhang et al., 2026) profiles the 24-hour single-cell transcriptomic response of 50 pooled cancer cell lines to 379 compounds at three doses (0.05, 0.5 and 5 µM). These perturbations were split across 14 plates, with each plate having its own vehicle (DMSO) control. We used its pseudobulk expression table, in which raw counts are summed over the cells of each cell line in each well (one sample per cell line, compound, dose and plate; some compound–dose combinations, including adagrasib at 0.05 µM on every plate, were profiled in more than one well), together with the number of cells per sample; samples with at least 10 cells were scored (see ‘Gene-set scoring with VISION‘), giving 64,804 treated and 1,388 DMSO samples (95,620,038 cells passing quality filters; median 1,872 transcripts per cell, where a transcript is a deduplicated read mapped to a unique molecule). Cell lines were matched to DepMap through their DepMap identifiers: 49 of the 50 lines have a match, and one of them (COLO 205) has no DepMap expression or copy-number profile, so it is left out of cell-line subsets that require these profiles; it is kept in all-line tests and in the BRAF V600E subset, which is defined from mutation calls alone. The drug response arm used the 0.5 and 5 µM doses; the 0.05 µM dose was held out, as we found responses at this dose are weaker and noisier (Zhang et al., 2026). Compound annotation is described in ‘Drug metadata‘.

#### Proprietary drug response transcriptomics atlas

The proprietary atlas was generated with the same single-cell platform as Tahoe-100M: 24-hour responses of 48 pooled cancer cell lines (all of which were also present in Tahoe-100M), to 1,783 compounds at the same three doses as Tahoe-100M (0.05, 0.5 and 5 µM; except adagrasib, profiled at 0.005, 0.05 and 0.5 µM), on 60 plates with vehicle (DMSO) controls and adagrasib on each plate. Pseudobulk samples were built and filtered as for Tahoe-100M, giving 259,906 treated and 8,521 DMSO samples with at least 10 cells (26,896,290 cells passing quality filters; median 2,220 transcripts per cell). Of the 48 lines, 47 have a DepMap match, and COLO 205 again has no DepMap expression or copy-number profile. As for Tahoe-100M, the drug response arm used the 0.5 and 5 µM doses.

#### Drug metadata

Compound annotations came from Tahoe’s curated compound database, covering 379 Tahoe-100M and 1,783 proprietary-atlas entries. The database was built using an agentic curation workflow that combined compound identifiers, structures and synonyms retrieved from PubChem with literature searches through Semantic Scholar and PubMed, supplemented by regulatory labels. For each compound, an agent extracted molecular targets and assigned mechanism-of-action labels, retaining supporting references. Target annotation prioritized direct biochemical or target-engagement evidence over downstream transcriptional effects. The mechanism-of-action vocabulary and classification rules were refined through expert review, and deterministic rules were applied across both atlases to harmonize the final annotations. Proposed mechanisms that were not represented in the controlled vocabulary were retained separately with a short rationale.

For each compound it records the structure (canonical SMILES, PubChem CID and the InChIKey of the parent compound), the primary molecular targets as gene symbols, a fine-grained mechanism-of-action label (77 labels across both atlases, e.g. ‘MEK inhibitor’, ‘RAS inhibitor’ or ‘VEGFR-dominant / anti-angiogenic multi-TKI’, plus ‘unclear’), a broad label for the direction of action (inhibitor / antagonist, activator / agonist, or unclear), and the supporting references (PubMed records and regulatory labels). Salt and hydrate forms of the same compound were merged into one drug unit by parent InChIKey (when the key was missing, by the compound name without the salt form), and their targets were united; this gives 359 drug units in Tahoe-100M. Compounds labelled as racemic were excluded from every comparison, because the behaviour of a stereoisomer mixture is hard to predict (six in the proprietary atlas, e.g. cobimetinib racemate, profiled alongside cobimetinib; none in Tahoe-100M), leaving 1,564 drug units in the proprietary atlas at the doses used. Counted over drug units (all doses), Tahoe-100M covers 66 fine mechanism-of-action labels, with a median of 3.5 drug units per label (20th–80th percentile, 2–6), plus 45 units labelled ‘unclear’; 281 of its 359 units have annotated targets, covering 274 genes, 127 of which are targeted by at least two units. The proprietary atlas covers 72 mechanism-of-action labels, with a median of 5 units per label (20th– 80th percentile, 2–26), plus 160 ‘unclear’ units; 1,023 of its 1,566 units (all doses) have annotated targets, covering 442 genes, 254 of which are targeted by at least two units. The ‘unclear’ label includes compounds with insufficient evidence for a mechanism-of-action assignment and compounds whose documented mechanism was not represented in the controlled vocabulary. Drug classes for the drug response arm were assembled from the fine mechanism-of-action labels and refined with the target annotations where a label grouped compounds of different selectivity; for example, EGFR / ERBB inhibitors were split into EGFR-selective, HER2-selective and pan-ERBB inhibitors by their annotated targets (see ‘Drug response arm’ and Table 1).

### Agentic gene-set generation from published resources

Candidate gene-sets were assembled in four steps. First, MSigDB candidate sets (Hallmark, C6 oncogenic, curated-pathway and Gene Ontology) were proposed per process by an agent when drafting the list of processes and candidates, before any validation. Second, for literature signatures, research agents (five, each covering about eight processes) nominated two to four published signatures per process, preferring well-cited perturbation or consensus sets; every reference was checked against PubMed / PMC, and nominations duplicating an MSigDB set were removed. After human review of the nominations, separate agents extracted the gene lists verbatim from the papers’ supplementary tables, following extraction rules registered in advance whenever a list had to be derived (e.g. the top-ranked genes, or a specific time point), and recorded the provenance of each list; mouse genes were mapped to human orthologs, and literature sets largely overlapping an MSigDB gene-set (Jaccard > 0.5) were dropped. Third, for MSigDB chemical and genetic perturbation (CGP) sets, after a mechanical pre-filter (15-500 genes, no near-duplicate of a Hallmark or C6 set), agents labelled the experimental context of about 2,800 CGP sets from their MSigDB descriptions (gene-sets derived from patient tumours, survival or prognostic comparisons, normal tissue or immune cells were removed) and scored them for cell-autonomous cancer relevance, recency and assignability to one of our processes; the top-scoring sets were added only for processes without a Hallmark or C6 set (13 candidates in the final collection), and this selection was frozen before validation. Fourth, after a first validation round, a targeted agent search proposed additional sets for processes whose candidates were weak or failing. In general, agents proposed and extracted gene-sets, while every inclusion decision was reviewed by the human authors.

### PROGENy gene-set retrieval and scoring

PROGENy pathway footprints (Schubert et al., 2018) were taken directly from the Bioconductor progeny package (version 1.28.0, human model), not through agents. Because VISION scores unweighted gene-sets, each weighted footprint was converted into signed gene bins, in two versions. Version A uses the top 100 genes per pathway, ranked by PROGENy p-value as in the package, split by sign; a sign bin is further split into higher- and lower-weight halves when both keep at least 25 genes. Version B uses the top 200 genes, with each sign bin split into equal bins of about 30-55 genes ranked by absolute weight. Each bin is scored with VISION, and the pathway score is the average of its bin scores weighted by the number of genes times the mean absolute weight of each bin, a step-wise analogue of the PROGENy weighted sum. For the EGFR, PI3K and estrogen footprints, binned scores closely tracked the exact PROGENy weighted sum (Pearson r = 0.91-0.99 for drug responses; 0.96-0.998 for DepMap baseline expression). Eleven of the 14 PROGENy pathways were assessed; TNFα, TRAIL and VEGF were left out as largely non-cell-autonomous signals in cancer cell lines (TNFα, in addition, signals through JNK, p38 and AP-1, not through NF-κB alone).

### Gene-set scoring with VISION

Gene-sets were scored with VISION (version 3.0.2) (DeTomaso et al., 2019), using calcSignatureScores with default settings. VISION z-normalizes each sample across genes and scores a gene-set as the mean normalized expression of its genes. For gene-sets defined as up- and down-regulated halves (_UP / _DN), genes of the down-regulated half enter with a negative sign, giving one signed score; each half was also scored on its own, as a separate candidate. A gene-set listed only as its down-regulated half is scored with a negative sign as well, so that its score rises when its genes fall. All expression data were restricted to a fixed universe of 19,215 genes (the protein-coding genes of the DepMap expression matrix), so that the normalization, and hence the score of a gene-set in a sample, does not depend on which other gene-sets are scored; gene-sets were restricted to this universe and kept if they retained at least 5 genes.

For DepMap, VISION was run once on all 1,719 cell lines, with expression on the TPM scale (log2(TPM+1) values back-transformed). For the drug response atlases, VISION was run separately for each plate on the pseudobulk samples with at least 10 cells, after normalizing raw counts with DESeq2 size factors computed within the plate (Love et al., 2014). The drug response of a treated sample was quantified as its score minus the mean score of the DMSO samples of the same cell line on the same plate; treated samples without a DMSO sample of their cell line on the plate (164 in Tahoe-100M and 314 in the proprietary atlas) were left missing. PROGENy pathway scores were composed from the VISION scores of their gene bins (see ‘PROGENy gene-set retrieval and scoring’).

### Genetic driver definitions

Genetic driver alterations were called per cell line and gene from the DepMap mutation and copy-number data, with OncoKB (version 7.6) (Chakravarty et al., 2017) defining oncogenic variants and the oncogene or tumour-suppressor role of each gene. Before annotation, variants in the same gene and cell line no more than 10 bp apart were merged into one event, unless read-backed phasing placed them on different alleles. Of the merged pairs, 98% were phased on the same allele; the remaining 2% lacked phasing information. Copy number was used relative to the ploidy of each line, with chromosome X values doubled in male lines (and in lines of unknown sex whose median chromosome X copy number was below 0.75). Oncogenes were called altered (gain of function) when carrying an OncoKB (likely) oncogenic SNV or indel with a gain-of-function or unspecified effect, or an amplification (copy number ≥ 3) of a gene whose amplification OncoKB annotates as oncogenic. Tumour suppressors were called altered only on strict bi-allelic loss: an OncoKB (likely) oncogenic loss-of-function SNV or indel that is homozygous (genotype 1/1 or allele fraction ≥ 0.7), or a deep deletion (copy number ≤ 0.3) of a gene whose deletion OncoKB annotates as oncogenic. This strict definition was chosen on a benchmark of 14 established tumour suppressors, each paired with a signature gene-set validated for its process in an earlier version of this analysis (Supplementary Figure S1). Wild-type lines carry no nonsynonymous SNV or indel in the gene, whatever its OncoKB annotation, no copy loss (copy number < 0.6) for tumour suppressors, no amplification for oncogenes, no fusion for fusion-driven oncogenes, and no other driver call (in particular, no TERT promoter mutation for TERT). Lines with only non-qualifying alterations are neither altered nor wild-type, so that each altered group is compared with clean wild-type lines.

Genes with both roles in OncoKB were classified by how often their alterations in DepMap lines were called gain- or loss-of-function: as oncogenes when gain-of-function calls predominated, as tumour suppressors when loss-of-function calls predominated, and excluded when both were rare; only NOTCH1 and NOTCH3 kept separate gain- and loss-of-function features. A gene received a driver feature when at least 15 lines were altered, or more than 20% of one lineage with at least 10 altered lines, giving 94 driver genes (49 tumour suppressors, 44 oncogenes and one dual-role gene, NOTCH1; NOTCH3 did not reach the threshold). Pathway modules (e.g. RAS / RAF / MEK / ERK, PI3K / AKT, p53, mismatch repair and homologous recombination) group genes that act in the same pathway. A line counts as altered in a module when at least one member gene carries a driver call as defined above (gain of function in an oncogene, strict bi-allelic loss in a tumour suppressor); the calls of every member gene are used, including genes below the prevalence threshold. A line counts as wild-type for a module only when every member gene is wild-type by the gene-level definition above; lines with only non-qualifying alterations in member genes belong to neither group. Beyond gene alterations, some tests used genome-wide features from DepMap (MSI score, chromosomal instability, aneuploidy and whole-genome doubling), published homologous-recombination deficiency labels (HRDsum and CHORD) (Dodson et al., 2024) and telomere-maintenance labels (Wu et al., 2025), and expression-defined groups (ER-high and AR-high lines, with ESR1 or AR log2(TPM+1) ≥ 4; 22 lines each). The tests used for each process are listed in Table 1.

### Evaluation framework

#### Overview

Each gene-set was evaluated for its assigned process through tests in two methodological arms, applied to three datasets. A test is one comparison: in the DepMap arm, the gene-set score for cell lines carrying a genetic driver alteration linked to the process against that of wild-type cell lines (or its correlation with a continuous cell-line feature); in the drug response arm, the differential gene-set score induced by the compounds of a drug class acting on the process against that induced by all other compounds. Each test is summarized by an area under the ROC curve (AUC) oriented to the expected direction, so that 0.5 means no effect and higher values mean an effect in the expected direction; when the expected effect is a decrease, 1 − AUC is used. The expected direction is set for each pair of gene-set and test, since a gene-set made of genes that fall with process activity is expected to move opposite to one made of genes that rise. Each dataset (DepMap, Tahoe-100M and the proprietary atlas) gives one arm value per gene-set and process, the mean of its oriented test AUCs over the tests that count toward validation (Table 1), and the validation rule combines these arm values. The tests were chosen per process when the list of processes and candidate gene-sets was drafted: an agent proposed the cognate genetic or other cell-line features and the drug classes acting on each process (see ‘Agentic gene-set generation from published resources’), and the authors reviewed and revised them over several drafts. A test was kept only when the direction of the expected effect could be stated in advance; tests without a clear expected direction were dropped (for example, PARP and ATR / ATM / DNA-PK inhibitors for the DNA repair processes, and the DepMap arm for senescence). Where a response requires a given genotype or expression of the drug target, the test was restricted to the matching cell lines (see ‘Drug response arm‘). The tests and expected directions for each process are listed in Table 1 they were fixed before the final validation run, except for one DepMap test added afterwards for EGFR, restricted to tyrosine kinase inhibitor-sensitizing variants (L858R, L861Q, S768I, G719X and exon 19 in-frame deletions), because about half of the lines with other EGFR driver alterations carry variants that are not sensitizing.

#### DepMap arm

For a binary feature (a driver gene, a pathway module or an expression-defined group), lines with the alteration were compared with the wild-type lines for the same gene or module (for expression-defined groups, with all other lines); lines falling in both groups were removed. The AUC is the probability that a randomly chosen altered line scores higher than a randomly chosen wild-type line, and its significance was assessed with a two-sided Mann-Whitney test. Because lineage can drive both baseline expression and the frequency of an alteration, the comparison was repeated within lineages: altered and wild-type lines were paired only within the same lineage stratum, and the pairs were pooled across the strata that contain both groups (a stratum is the combination of lineage labels a line carries, giving 38 strata). For the final validation rule and for ranking, the value of a test is the smaller of its two oriented AUCs, across all lines and within lineages, so that an effect must hold in both; if more than one genetic driver or other contrast is tested for a process, the DepMap arm value is the mean of these per-test values. For continuous features (e.g. MSI score or chromosomal instability), the association was measured by Spearman correlation (Pearson for the MSI score, whose distribution is bimodal), both across all lines and after regressing the score and the feature on the lineage labels; each correlation r was placed on the AUC scale as (1 + r) / 2, oriented to the expected direction, and the smaller of the two values was kept. Both AUCs are reported for each test, the first with its Mann-Whitney p-value (for continuous features, the p-value of the correlation) and the second with a two-sided t-test of the alteration coefficient in an ordinary least-squares regression of the gene-set score on the alteration and the lineage labels across all lines (for continuous features, the same test on the feature coefficient); p-values are not used by the validation rule.

#### Drug response arm

For each atlas and dose (0.5 and 5 µM), each drug unit was summarized by the median score change of its treated samples (pseudobulk of one cell line, compound, dose and plate), taken over all plates and over the cell lines of the test’s line subset. Most tests use all cell lines with a DepMap match; where the expected response depends on genotype or on expression of the drug target, only the matching lines were used, defined from the DepMap features described above: for example, TP53 wild-type lines for DNA-targeted chemotherapy in the p53 pathway signature test, RB1 wild-type lines for CDK4/6 inhibitors, KRAS G12C lines for KRAS G12C inhibitors, BRAF V600E lines for BRAF V600E inhibitors, PIK3CA-altered lines for alpelisib, ERBB2-altered lines for HER2 inhibitors, and lines expressing the glucocorticoid receptor gene NR3C1 for glucocorticoid receptor agonists. The estrogen tests were run within the single ER-high cell line of each atlas. A test compares the medians of the drug units in the class with those of all other drug units at the same dose and in the same line subset: the AUC is the probability that a randomly chosen drug unit of the class has a higher score change than a randomly chosen other drug unit, oriented to the expected direction, and a two-sided Mann-Whitney p-value is reported when the class has at least three drug units. Comparing a class with all other compounds, rather than with DMSO alone, removes the response common to any drug treatment. For each atlas, the arm value of a gene-set is the mean oriented AUC over the counted tests of its process at both doses. Tests that count toward the arm value are listed in Table 1, normally the primary drug class of each process in the cell lines where it is expected to act; the others (controls in lines where no response is expected, e.g. DNA-targeted chemotherapy in TP53-mutant lines, secondary and exploratory classes, and classes shown for description only) are reported in Supplementary Table S2 but not counted.

#### Validation rule and final selection

A dataset supports a gene-set when its AUC value is at least 0.55 and opposes it when the AUC value is 0.45 or lower; values in between are neutral. A dataset is testable for a process when it has at least one test that counts toward validation and for which an AUC can be computed. A gene-set is validated for a process when it is supported by more than half of its testable datasets and opposed by none: with one testable dataset it must be supported there, with two by both, and with three by at least two. In terms of arms, a validated gene-set is never opposed by either arm, and is supported by both when DepMap and a single drug response atlas can test its process; when both atlases can, the drug response arm can validate a gene-set on which DepMap is neutral, but not if opposed by DepMap. P-values do not enter the rule, but the authors considered them when reviewing the results; for example to prefer, between near-tied candidates, the one whose effect remained significant after lineage adjustment. The thresholds were set during the review of the provisional results; a stricter version (0.60 and 0.40) is reported in the comparison with random gene-sets.

The candidates of each process were ranked by an aggregate AUC that weighs genetic and drug evidence equally, AUC_aggregate = mean(AUC_DepMap, AUC_drug), with AUC_drug = mean(AUC_Tahoe-100M, AUC_proprietary), where each term is an arm value and arms that are not testable for the process are left out of each mean. Of the 268 gene-set and process pairs, 264 were ranked candidates. Four gene-sets were scored but excluded from selection. REACTOME_RESPONSE_OF_EIF2AK4_GCN2_TO_AMINO_ACID_DEFICIENCY, REACTOME_SENESCENCE_ASSOCIATED_SECRETORY_PHENOTYPE_SASP and REACTOME_TELOMERE_MAINTENANCE were disqualified because most of their genes belong to large complexes (ribosomal proteins, histones or RNA polymerase II subunits; 90 of 102, 67 of 111 and 57 of 112 genes), so that their scores mainly track proliferation and translation capacity rather than the named process. LIT_Sawada2005_PLD (TFEB lysosome program) was excluded as circular: it was derived from lysosomotropic drugs in a cell line represented in the drug panels, the same design as its drug test.

The selected gene-set of a process is its top-ranked candidate, with two adjustments. First, circularity (see ‘Circularity grading‘): when the top-ranked set is graded MODERATE or higher on an arm, a less circular candidate that validates and lies within 0.02 of its aggregate AUC (0.04 when the grade is HIGH) is selected instead; larger gaps were reviewed case by case (p53, EMT and the integrated stress response). Second, the authors reviewed every process and, when candidates were close to a tie, preferred the more widely used or more broadly derived set; for example, the Tirosh S and G2M phase genes, the default cell-cycle lists of common single-cell workflows, over a meta-analysis-based alternative within 0.005 in aggregate AUC. The selected set is the top-ranked candidate in 24 of the 37 tested processes.

For the three processes without a validated candidate (apoptosis, telomere maintenance and the TFEB lysosome program), the top-ranked set is reported and labelled as not validated.

### Circularity grading

#### Overview

Some candidate gene-sets were derived using contrasts similar to those used to test them, sometimes in the same cell lines, which inflates their apparent performance. Circularity was graded for every gene-set, process and arm on a five-level scale (HIGH, HIGH/MOD, MODERATE, LOW, NONE). The principle is that a gene-set is circular for a test when its genes were selected on the same kind of contrast the test measures, and more so when this was done in the same cell lines. Because neither arm uses engineered genetic perturbation as evidence, gene-sets derived from engineered genetic perturbations (knockdown, knockout or overexpression) are graded NONE on both arms; the only exception is small molecule-mediated protein degradation, when the test relies on a degrader drug (for example, a gene-set derived by degron-induced loss of MYC, tested against the MYC degrader WBC100). Curated pathway gene-sets (KEGG, Reactome, Gene Ontology, PID and WikiPathways) were graded NONE by default. Hallmark gene-sets were graded LOW by default, a grade justified by their curation from many founder gene-sets and supported by grading those founders where they could still be retrieved (some have been retired from MSigDB). All other gene-sets were graded from recorded facts about their derivation. No gene-set graded HIGH was selected; HIGH/MOD was accepted in only 5 of the 37 processes (chromosomal instability, homologous recombination, estrogen, HDAC and PI3K / AKT), where the less circular alternatives performed worse and the trade-off was judged acceptable.

#### DepMap arm

For the DepMap arm, the grade combines the relation between the cell-line feature used to select the genes and the feature used in the evaluation framework test. For example, genes selected using expression association with TP53 mutation status would be considered the same criterion as testing for TP53 bi-allelic loss; genes selected using expression association with NFE2L2 gain-of-function mutations would be considered a related criterion to testing for KEAP1 bi-allelic loss. The grade also depends on the experimental source the genes were selected from: one option is ‘mostly the same cell lines as DepMap’ (more than 65% of the cell lines used to derive the gene-set are name-matched to DepMap cell lines, however few they are and whatever the experimental dataset), the other option is ‘partial overlap’ for more limited (or no overlap at all) with DepMap cell lines or for tumours. Selection on the same feature is HIGH in mostly DepMap cell lines or HIGH/MOD for partial overlap; selection on a related feature is HIGH/MOD in mostly DepMap cell lines or MODERATE for partial overlap; selection on an unrelated feature is NONE for this arm (including genes selected on the response of cells to a natural ligand or a small molecule). Gene-sets compiled from several sources are graded based on the experiments relying on the same or a related feature: the grade those experiments receive under the rules above is kept when they make up at least half of all the experiments behind the gene-set, lowered by one step when they make up one third to one half, and capped at LOW below one third; these multiple-source gene-sets are never graded below LOW. For example, PROGENy hypoxia was graded LOW because only 1 of its 65 experiments was selected on the same feature (VHL mutation, in tumours); Van der Flier 2007 WNT/ TCF targets kept the MODERATE grade of one of its two experiments, which compared colorectal tumours (mostly WNT-driven) with normal epithelium (a related feature, in tumours).

#### Drug response arm

For the drug response arm, the grade depends on how much of the selection data came from perturbation agents with the same mechanism as the drug class of the test (full match: the same compound or class) or acting on the same signalling axis (partial match, e.g. MEK or BRAF inhibitors for a KRAS test). With F and P the shares of the selection data from full- and partial-match perturbation agents, the score T = F + P / 2 gives HIGH/MOD above 2/3, MODERATE between 1/3 and 2/3, LOW below 1/3 or NONE when none of the selection data came from matching agents, raised by one step when most of the matching data come from cell lines of the drug response atlases. For example, 69 of the 196 experiments behind the PROGENy MAPK footprint used MEK, RAF or BRAF inhibitors: a full match for the RAS / RAF / MEK / ERK tests (T = 0.35, MODERATE) but a partial match for the KRAS tests, because KRAS does not signal exclusively through RAF / MEK / ERK (T = 0.18, LOW).

#### Information extraction and verification

The facts behind each grade (selection feature, data type, cell lines, and the compounds or other treatments used, with the share of the source experiments each accounts for) were extracted from the source publications by AI agents and reviewed by the authors; grades were then computed from the facts by code, which records the reason for each grade. As a check, the sources of the 132 fact-based gene-sets were re-read by two independent agents per batch, blind to the existing facts and grades; graded by the same code, the two readings agreed with each other on 199 of 202 gene-set and arm grades and with the existing grades on 189, and every difference was reviewed. How the grades are used to select gene-sets is described in ‘Validation rule and final selection’.

### Proliferation sensitivity analysis

Drug response is often driven largely by effects on proliferation (Szalai et al., 2019), and baseline expression in cell lines also varies with proliferation. We therefore tested whether validation of the selected gene-sets depends on proliferation, inferred from expression as the scores of the Tirosh S-phase and G2/M gene-sets (Tirosh et al., 2016), since inferred cell-cycle phase was a prominent factor explaining single-cell expression variation in Tahoe-100M (Zhang et al., 2026). The analysis covered every process whose selected gene-set correlates with inferred proliferation (Pearson |r| > 0.25 with the S, G2/M or combined S and G2/M score, at baseline in DepMap or for drug-induced changes), 25 processes in total; within each process, all candidate gene-sets were corrected and re-evaluated, so that ranking and selection could be compared before and after correction.

In the DepMap arm, each gene-set score was regressed on the S and G2/M scores across all cell lines (gene-set score ~ S score + G2/M score), and the AUCs (across all lines and within lineages) were recomputed on the residuals; the lineage-adjusted p-value was instead taken from a single regression including all terms (gene-set score ~ alteration + S score + G2/M score + lineage labels). In the drug response arm, each gene-set’s score change was regressed on the S and G2/M score changes across all treated samples, separately for each atlas and dose (gene-set score change ~ S score change + G2/M score change), and the class tests were repeated on the residuals. The validation rule and the aggregate AUC were then recomputed from the corrected arm values. The correction is deliberately conservative: it removes any effect shared with proliferation, including effects that are part of the process itself. As a check of the method, it removed or reversed the response of four cell-cycle gene-sets to CDK4/6 inhibitors in RB1 wild-type lines, the expected outcome for a known proliferation effect (proprietary atlas: AUC 0.95–1.00 before correction, 0.11–0.67 after).

This is a sensitivity analysis; the main results use uncorrected scores, with one exception. DNA repair is closely coupled to DNA replication, and the scores of its candidate gene-sets track inferred proliferation in DepMap (Spearman ρ up to 0.86 with the combined S and G2/M score); only for this process, the DepMap validation tests therefore use scores residualized on the combined S and G2/M score.

### Performance compared to randomly-sampled gene-sets

To assess how easily a gene-set passes the validation rule, we matched a random gene-set to each of the 264 ranked gene-set × process pairs and evaluated it for the same process. Random gene-sets were drawn in three ways: (i) uniform, replacing each gene of the candidate with a gene drawn at random from the same expression-level bin; (ii) Hallmark-weighted, sampling genes by expression bin as in (i), but drawing only genes that belong to at least one Hallmark gene-set (4,367 genes), with probability proportional to the number of Hallmark gene-sets that contain them, so that the random genes resemble curated pathway content (when a bin held too few eligible genes to replace all of the candidate’s genes in it, the remaining genes were drawn from the adjacent bin); and (iii) real MSigDB gene-sets (Hallmark, C6 or curated canonical pathways) of similar size (0.8 to 1.25 times the size of the candidate, or 0.67 to 1.5 times below 30 genes), sharing less than half of their genes with the candidate (Jaccard index < 0.5) and excluding the other candidates of the same process. Genes were drawn from the 15,718 genes of the Hallmark, C6 and curated pathway collections measured in DepMap and in both atlases, divided into 20 equal-sized bins of expression level: each gene was ranked by its mean expression across DepMap cell lines and across the DMSO samples of all cell lines on two plates of the proprietary atlas, and the two ranks were averaged, so that each gene has a single expression bin and the same random gene-sets are used in all arms. Random gene-sets for null (i) and (ii) copied the structure of their candidate (a plain gene-set, a signed _UP / _DN pair, or PROGENy bins with their signs and weights), whereas real MSigDB gene-sets were scored as plain gene-sets; for 45 candidates, fewer than 100 MSigDB gene-sets met the size criteria (as few as 2), so these were reused across rounds. All random gene-sets were tested with the tests and expected directions of their candidate.

We performed 100 gene-set sampling rounds, in each of which every candidate received one random counterpart. Three statistics were computed, the first two under the validation rule and under a stricter version (0.60 and 0.40): (i) the share of candidates passing the rule and the share of their random counterparts passing it, the latter summarized as the median and interquartile range over the 100 rounds; (ii) the same shares for the selected gene-set of each process and for the top-ranked random gene-set of that process, obtained in each round by ranking the random counterparts of the process candidates by aggregate AUC, as the candidates were ranked; and (iii) the number of processes in which the top-ranked random gene-set has a higher aggregate AUC than the selected gene-set, per round (summarized over rounds), and for each process the number of rounds in which this happens. Because the review by the authors cannot be applied to random gene-sets, the top random gene-set was chosen by aggregate AUC alone. As a control, all candidates were rescored in the same runs and reproduced the main results.

### Drug-class specificity analysis

To test whether selected gene-sets separate only their cognate drug classes (i.e. used to test them, Table 1) or also additional drug classes, we visualized their separation AUC in two heatmaps. We considered the selected and validated gene-sets, for the processes with a cognate drug class of at least three drugs in that atlas: 18 gene-sets for 19 processes (16 in each atlas), as RAS / RAF / MEK / ERK and KRAS share PROGENY_MAPK_A. The drug classes considered are those used in the drug response tests for these processes. Two heatmaps are needed because the cell line subsetting (all cell lines or a cell line subset, such as TP53 wild-type lines) can be applied at the gene-set level or at the drug class level. In both heatmaps, gene-sets are displayed at the rows and drug classes are displayed at the columns. In the first heatmap, cell line subsets are applied to drug classes, so that within each column every gene-set is scored for a given drug class on the same cell lines; in the second heatmap, cell line subsets are applied to gene-sets, so that within each row every drug class is scored on the same cell lines for a given gene-set. Heatmap cells show the signed AUC (2·AUC − 1) of the drug class against all other drugs (as in the drug response arm), averaged over 0.5 and 5 µM; for two gene-sets whose score decreases with process activity (CHICAS_RB1_TARGETS_SENESCENT and IGARASHI_ATF4_TARGETS), the sign is flipped so that positive values mean higher process activity.

Specificity was then quantified by ranks of the AUC in the expected direction, for each pair of selected gene-set and cognate drug class, on the cell lines of its validation test (all lines or a line subset). The row rank is the rank of the cognate drug class among competing classes. For this rank, the annotated mechanism-of-action classes with at least three drugs were also scored, giving 49 classes in all in Tahoe-100M and 63 in the proprietary atlas; competitors exclude the gene-set’s other cognate classes and any class sharing a drug with them. The column rank is the rank of the cognate gene-set among the selected gene-sets for which the class is not a cognate class; because these have no expected direction for the class, the deviation of the cognate gene-set from 0.5 in the expected direction was compared with their absolute deviations, |AUC − 0.5|. For each atlas and dose, the median rank over cognate pairs (22 in Tahoe-100M, 21 in the proprietary atlas; for column ranks, the best rank of each class and line subset, 16 and 15) was compared with two nulls: 100 permutations of the drug-to-class labels, and a selection-matched null, in which each selected gene-set was replaced by the top-ranked random gene-set of its process in each of the 100 rounds of the comparison with random gene-sets, for each of the three ways of sampling (see ‘Performance compared to randomly-sampled gene-sets‘), and rescored on the same lines against the same competitors. Because the selected gene-sets were chosen partly on their cognate drug class, the selection-matched null is the stricter comparison. One-sided p-values are the fraction of null rounds with a median rank at least as good as observed, with one added to numerator and denominator (minimum 0.01). The ranks shown with the heatmaps were computed on the AUC averaged over the two doses, keeping the best rank when a row or column has more than one cognate pair.

### MOA separation performance compared to all gene-sets

To assess how much of the drugs’ mechanism-of-action (MOA) structure the signature panel captures, we compared it with a broad feature space built from MSigDB v2026.1 (Hallmark, C2 canonical pathways, C2 chemical and genetic perturbations, C5 Gene Ontology and C6 collections; gene-sets of 15 to 500 genes; 10,094 gene-sets used in Tahoe-100M and 10,092 in the proprietary atlas). All gene-sets were scored on every plate of both atlases with the same VISION procedure as the signatures (see ‘Gene-set scoring with VISION’), as differential scores against the vehicle samples of the same cell line and plate. The panel comprised 37 gene-sets: the 33 selected and validated gene-sets (of the 34 validated processes, KRAS and RAS/RAF/MEK/ERK share PROGENY_MAPK_A), and the four Hallmark metabolic gene-sets (glycolysis, oxidative phosphorylation, fatty-acid metabolism and xenobiotic metabolism) that were not tested but kept based on source authority.

Each drug at a fixed dose (0.5 and 5 µM, analyzed separately) was represented by the median differential score of each gene-set across its samples (cell lines). An alternative representation with one value per cell line (lines concatenated, missing lines imputed from the most similar drugs by Euclidean distance) separated MOA classes less well and was not used. Each gene-set was standardized across drugs.

To compare feature spaces of equal size, the standardized MSigDB matrix was reduced by principal component analysis, fitted on all drugs at each dose, to its top 37 components, the size of the panel; these hold 92% of the variance in Tahoe-100M and 79% in the proprietary atlas. This number performed well against data-driven alternatives: the number of components above a parallel-analysis threshold (95th percentile of 20 column-wise permutations; 22 and 24 components in Tahoe-100M, 53 and 54 in the proprietary atlas, at 0.5 and 5 µM) separated MOA classes less well than 37. The components were whitened (scaled to unit variance). MSigDB contains many overlapping gene-sets for well-studied processes, such as the cell cycle, which inflate the variance of the components that describe them; whitening gives each component equal weight. Whitening also improved MOA separation over unwhitened components (at k = 5, by 0.09 to 0.22 in log odds ratio above the null) and was adopted.

MOA classes were the fine mechanism-of-action labels of the compound annotations (see ‘Drug metadata’); drugs labelled ‘unclear’ were excluded. MOA classes with at least three drugs provided queries, and drugs of smaller classes remained as possible neighbours (at 0.5 µM, Tahoe-100M: 314 drugs, 276 queries in 42 classes; proprietary atlas: 1,396 drugs, 1,370 queries in 56 classes). For each class, the k nearest neighbours of its drugs (the drugs with the highest Pearson correlation between their vectors, in each feature space) were counted as same-MOA or other-MOA and compared with the counts expected by chance in a 2 × 2 table; the classes were combined with the Mantel–Haenszel pooled odds ratio (0.5 added to each cell), reported as a natural log, for k = 1 to 50. For class i, with n_i_ query drugs among the N drugs of the pool, a_i_ is the number of same-MOA neighbours among the k nearest neighbours of its drugs and b_i_ = k·n_i_ − a_i_ the number of other-MOA neighbours; taking every other drug of the pool as a possible neighbour, the counts expected by chance are c_i_ = n_i_(n_i_ − 1) same-MOA and d_i_ = n_i_(N − n_i_) other-MOA drugs. With T_i_ = a_i_ + b_i_ + c_i_ + d_i_,

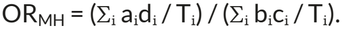

Significance was assessed against 1,000 shuffles of the MOA labels within plates (each drug assigned to the plate holding most of its samples), keeping the class sizes; p = (1 + shuffles at or above the observed value) / 1,001. Curves are shown as the excess over the mean of their own within-plate null.

Part of the panel was validated with drug classes from the same atlases. To exclude this potential circularity, the analysis was repeated after removing every drug whose MOA class contained a drug used in the drug tests of a validated process, as queries and as neighbours (19 classes and 82 of 314 drugs in Tahoe-100M; 22 classes and 168 of 1,396 drugs in the proprietary atlas, at 0.5 µM); 28 and 40 query classes remained. Standardization and principal components remained fitted on all drugs.

### Agentic use example

The question was run with Tara’s plugin evaluation harness (Claude Code 2.1.316) against the Tara server (version 0.5.1) and the public Tahoe-100M release on 2 November 2026: agent model Claude Opus 5.5, three fresh sessions per condition, at most 24 turns each, every server reply recorded. With the panel, the agent used the current plugin (0.5.0). Without the panel, it used the plugin released before it (0.4.0), and a proxy removed the panel from every server reply (the validated-signatures tool, the process argument of the pathway-score tool and every validation field), which reproduces the 0.4 server. A language-model judge graded each answer (three votes, majority) against the public rubric and the validated readout’s direction. Figure 8b summarizes oriented AUC for the 11 candidate gene-sets by validation arm. Figure 8c reports oriented signed AUC (2 × AUC − 1, positive for lower scores under the inhibitor) for each of 12 PI3K-pathway inhibitors versus the other 358 Tahoe-100M drug units, using median score changes across the 49 DepMap-matched lines and averaging the

AUCs at 0.5 and 5 µM. Figure 8d shows drug-minus-vehicle VISION scores for capivasertib and alpelisib in 50 Tahoe-100M lines, with each line’s score change averaged across 0.5 and 5 µM. Tara serves 379 drug labels, salt forms counted separately; the validation used 359 parent compounds.

### Data and code availability

Supplementary Tables S1–S4 describe the gene-sets, tests and validation results. We plan to make the panel available through Tara, Tahoe’s autonomous research agent plugin (https://tahoelabs.ai/tara). Tara connects AI agents that researchers already use, such as Claude Code and Codex, to Tahoe-100M and other public datasets; users ask questions in natural language, and no data download is needed. The planned release will identify the selected gene-set for each process, show its validation status and list the ranked alternatives. The release will also provide Tahoe-100M scores for the selected gene-sets by drug, dose and cell line. Supplementary Tables S2–S4 give the tested DepMap contrasts and the evidence from each arm. Expression data and gene-set scores from the proprietary atlas are not released.

The analysis code used to generate the reported DepMap and Tahoe-100M values is available from the authors on request. Reproducing the DepMap driver-based results requires access to licensed OncoKB annotations. Tahoe-100M (Zhang et al., 2026), DepMap and MSigDB are publicly available (see ‘Data sources’). Results that depend on the proprietary atlas cannot be reproduced outside Tahoe, because the atlas is not publicly available.

### AI use

An earlier, simpler version of this analysis was developed by the human authors with limited AI support. For the present version, Claude Code (Anthropic) with Claude Opus 5.5 was used extensively for gene-set collation and data analysis. Agents proposed candidate gene-sets, extracted gene lists from publications and triaged MSigDB CGP gene-sets (see ‘Agentic gene-set generation from published resources’), and wrote and ran the analysis code on Databricks. Analysis decisions were made or approved by the human authors and recorded, together with the code, run identifiers and outputs, in dated study ledgers, so that each step can be traced and rerun internally. Claude Code with Claude Opus 5.5 was also used for manuscript drafting. It drafted parts of the text, including Methods and Results subsections, and retrieved the reported numbers directly from the analysis outputs. Separately, the compound target annotations of Tahoe-100M had been standardized with GPT-4o, with manual inspection of a subset of compounds (Zhang et al., 2026). Thorough and interactive human review of analysis methodology, results and manuscript wording was performed by the authors. However, line-by-line code review was not performed. Code correctness was checked instead by reproducing earlier outputs from frozen inputs, by automated consistency checks in the analysis code, by positive-control checks, by independent re-analysis of selected results by a second author, and by investigating any result that conflicted with expectations or with the methods description. The authors take full responsibility for the manuscript.

## Supplementary Material Directory

Supplementary Tables S1–S4 are provided as four tabs of one spreadsheet.

- **Supplementary Table S1**. Gene-set membership: the genes (HGNC symbols) of every gene-set in this study.
- **Supplementary Table S2**. Test definitions: for every test, including the supportive / display-only tests not shown in Table 1, the DepMap contrast features and group sizes, and the drug class, drugs and cell lines used.
- **Supplementary Table S3**. Candidate gene-sets: for each gene-set and process pair, its source and reference (publication or database record), size, circularity grade, aggregate AUC and call for each arm, validation and selection.
- **Supplementary Table S4**. Results of every test: AUC, p-value and group sizes for each candidate gene-set, test, atlas and dose.
- **Supplementary Figure S1**. Tumour suppressor coding: AUC of tumour suppressor and gene-set pairs at each level of alteration coding (see ‘Genetic driver definitions‘).
- **Supplementary Figure S2**. Comparison with randomly sampled gene-sets under the two sampling schemes not shown in Fig 5b (Hallmark-weighted genes and real MSigDB gene-sets).

