## Supplementary Figure S1 for "Tahoe Signatures: a validated gene-set resource for interpreting perturbation transcriptomics"

### Strict bi-allelic loss carries the tumour-suppressor signal; mono-allelic calls sit near chance

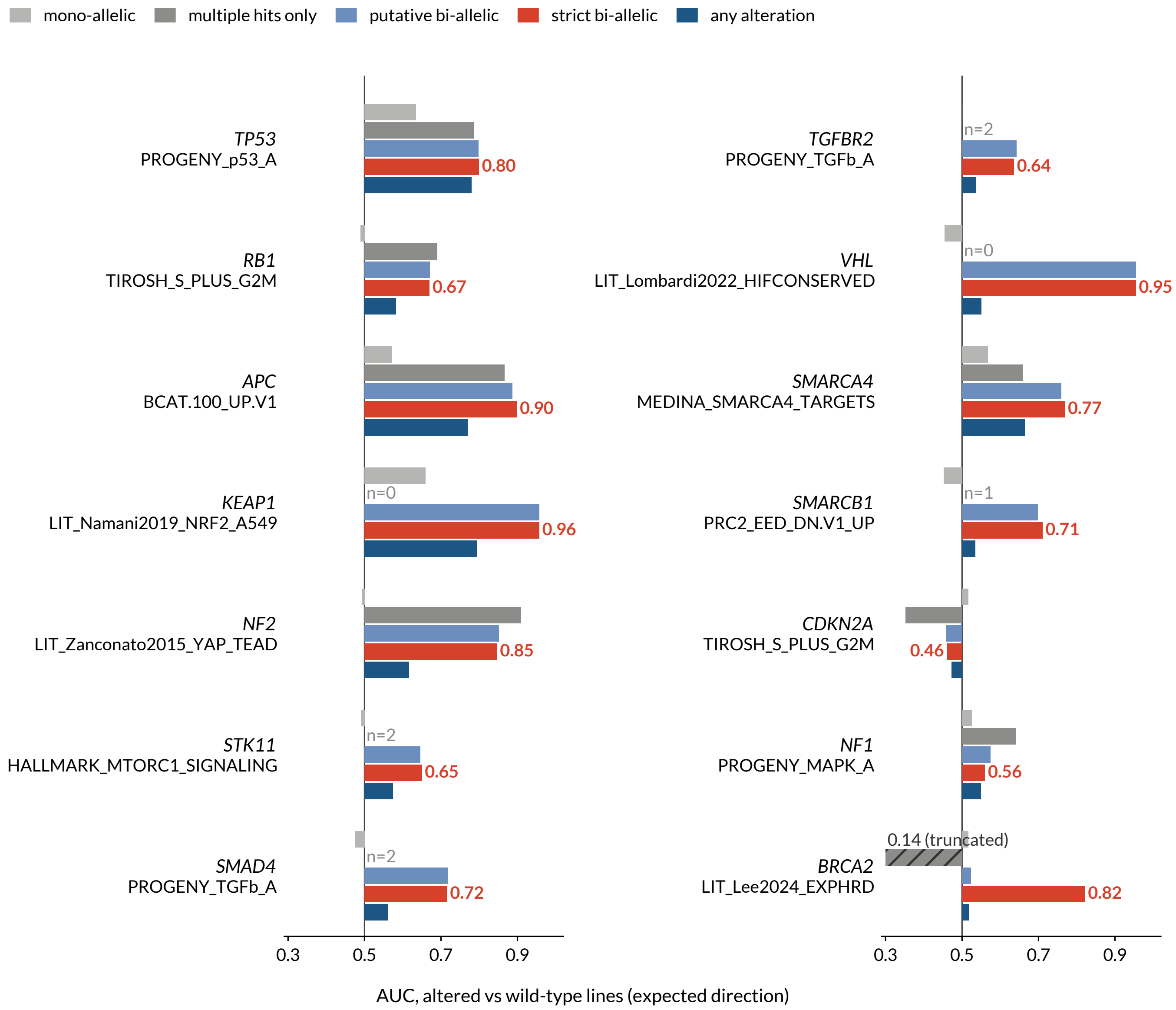
