## Supplementary figures and images for "Tahoe Signatures: a validated gene-set resource for interpreting perturbation transcriptomics"

### Supplementary Figure S2

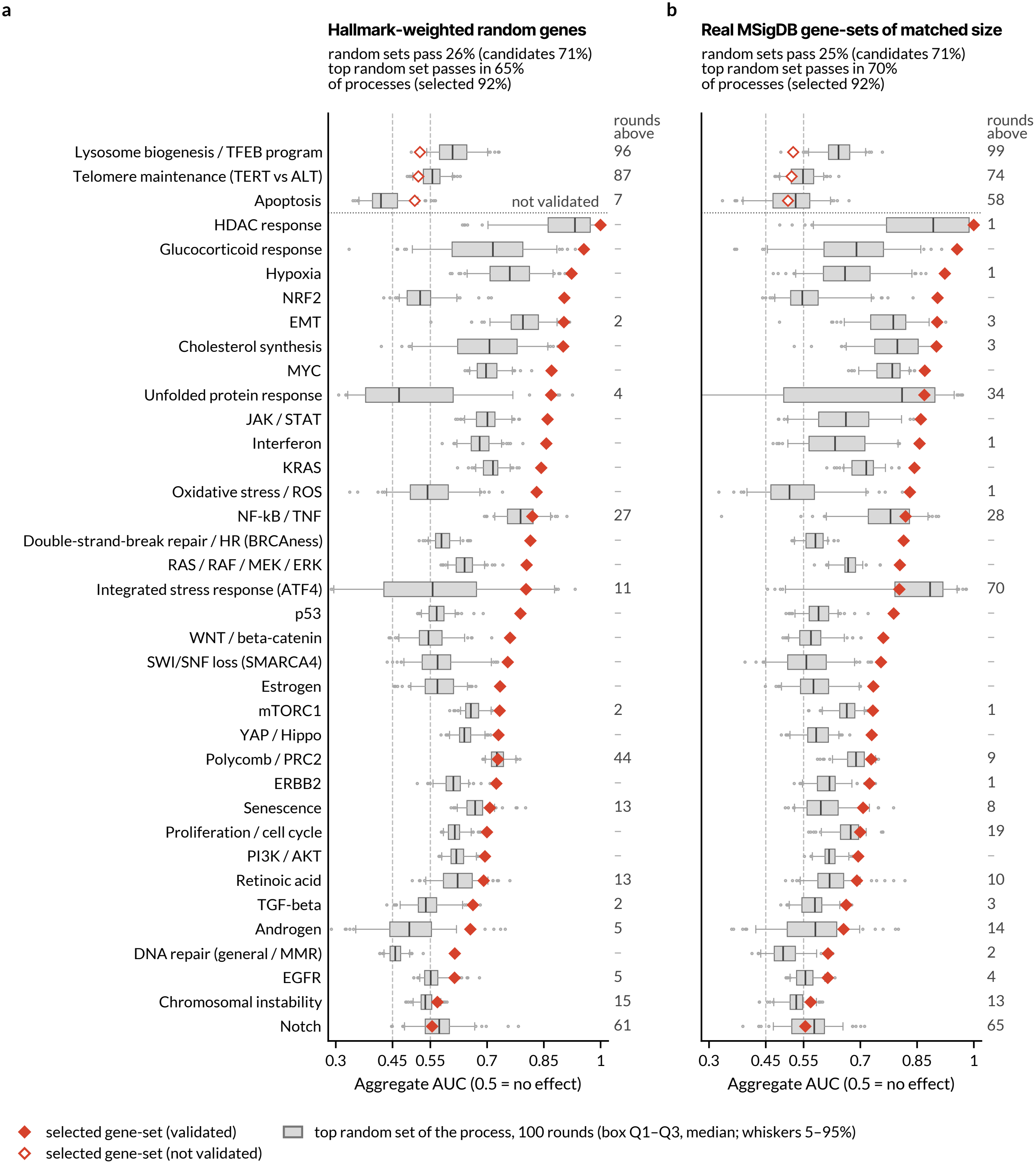

a
Hallmark-weighted random genes
random sets pass 26% (candidates 71%)
top random set passes in 65%
of processes (selected 92%)
b
Real MSigDB gene-sets of matched size
random sets pass 25% (candidates 71%)
top random set passes in 70%
of processes (selected 92%)
rounds above
rounds above
Lysosome biogenesis / TFEB program 96 99
Telomere maintenance (TERT vs ALT) 87 74
Apoptosis 7 58
not validated
HDAC response – 1
Glucocorticoid response – –
Hypoxia – 1
NRF2 – –
EMT 2 3
Cholesterol synthesis – 3
MYC – –
Unfolded protein response 4 34
JAK / STAT – –
Interferon – 1
KRAS – –
Oxidative stress / ROS – 1
NF-kB / TNF 27 28
Double-strand-break repair / HR (BRCAness) – –
RAS / RAF / MEK / ERK – –
Integrated stress response (ATF4) 11 70
p53 – –
WNT / beta-catenin – –
SWI/SNF loss (SMARCA4) – –
Estrogen – –
mTORC1 2 1
YAP / Hippo – –
Polycomb / PRC2 44 9
ERBB2 – 1
Senescence 13 8
Proliferation / cell cycle – 19
PI3K / AKT – –
Retinoic acid 13 10
TGF-beta 2 3
Androgen 5 14
DNA repair (general / MMR) – 2
EGFR 5 4
Chromosomal instability 15 13
Notch 61 65
0.3 0.45 0.55 0.7 0.85 1
Aggregate AUC (0.5 = no effect)
0.3 0.45 0.55 0.7 0.85 1
Aggregate AUC (0.5 = no effect)
selected gene-set (validated)
selected gene-set (not validated)
top random set of the process, 100 rounds (box Q1–Q3, median; whiskers 5–95%)
